# Do protein-level feature inputs improve post-translational modification prediction?

**DOI:** 10.64898/2026.12.06.770618

**Authors:** Justin Li, Ji Yu

**Affiliations:** Biomedical Informatics & Genomics, Tulane University School of Medicine, New Orleans, LA, USA; Genetics and Genome Sciences, University of Connecticut Health Center, Farmington, CT, USA

## Abstract

Machine-learning based algorithms can predict whether a protein residue would undergo a post-translational modification (PTM) in cells, by modeling the problem as a binary classification over the local peptide sequences surrounding the candidate sites. Predictors with better accuracy are continuously sought after due to the importance of PTM in translational applications, and the high cost of experimental evaluations. Here we explore whether and how much the addition of protein-level feature inputs, e.g., a protein language model embedding, such as ESM-2, in addition to local peptide sequences, would improve the predictor quality. The question is complicated by the subtle interactions between the protein-level features and the so-called “donor rule” - how one would sample the negative examples for model training. We show that restrictive donor rules, which are thought to enhance the quality of the training data by ensuring the negative examples are of a high confidence, are in fact harmful for model building in this case, because the rules entice the model to learn an incorrect relationship between the annotation depth and the propensity of PTMs at a per-protein level. Instead, we found that the optimal training protocol should employ an unrestrictive donor rule, in which case the protein-level features consistently improved the trained model in all tasks we evaluated and on both human and murine proteomes.

## Introduction

Post-translational modifications (PTMs) diversify the proteome and regulate protein activity, stability, and localization [1]. Modification sites in human genomes are evolutionarily constrained and associated with diseases [2]. Molecules involved in the PTMs, especially protein kinases, which catalyze phosphorylation, are major classes of drug targets [3]. Computational tools for predicting PTMs are thus valuable for discovery and clinical translation. Site predictors have been reported in the literature [4–9] - they can be used to rank candidate residues on proteins that have not been studied and to choose sites for experimental validation. Most current predictors are enzyme-agnostic: They are trained on sites identified by experiment, predominantly mass spectrometry, and treat the problem as binary classification over the local peptide sequences surrounding the candidate sites [4, 5].

More recently, researchers have started to look beyond the local sequence as input for PTM predictions. A PTM results from an enzyme acting on a substrate protein, so its propensity depends on the interaction, localizations, and expressions of both the enzyme and the substrate. While a recognition motif on the substrate is a critical factor in deciding whether a site gets modified, it is not the only factor and may not even be a dominating factor in live cells. Protein-level input that confers the substrate identity has been postulated to improve the PTM predictors. For example, interaction-network embeddings have been reported to improve site prediction when combined with local sequence [4, 7], and protein-level functional descriptors to do the same across kinases [8]. Frozen protein language-model embeddings, pooled over the full sequence, are now a common protein-level input [9, 10].

We set out to independently evaluate whether and how much protein-level inputs help with PTM predictions; our main interests are the issue of dataset construction and the potential problem of data leakage [11–13]. A subtle complication comes from the fact that the negative labels of the dataset are not experimentally observed but are sampled from candidate sites that did not appear in experiments as positives. An experimentally detected PTM is strong evidence that a site is indeed modified, but an undetected site may be attributed to many alternative reasons, such as a limited detection sensitivity, low expression level, or the fact that the site belongs to a protein that was not assayed. In practice, dataset builders restrict the negative labels to the subset of proteins that have enough positive PTM labels, which lends a higher confidence to the negative labels [4, 6]. The idea is that for a protein with many detected PTMs, an “undetection” should have meant that the site is truly an unmodified one. We use the term “donor rule” to refer to the specific requirement a protein must satisfy to qualify for the negative site sampling.

It is not difficult to see that the donor rule could interact with protein-level inputs in unintended ways. For example, a protein that fails to satisfy the donor rule contributes only the positive and no negative sites. This constitutes a potential channel for data leakage, because the model may simply remember this and always predict a positive when such proteins are encountered. A protein-disjoint train/test split eliminates this trivial data leakage channel by ensuring that the test examples are drawn from proteins that had never appeared in the training set. However, it is unclear whether this treatment is sufficient to remove other, more subtle, interactions that may affect model building.

Here we present evidence that the donor rule shapes what a model learns even when training and test datasets are protein-disjoint. Specifically, we show that a protein-level input, such as a language model embedding, allows a model to infer a protein’s annotation depth directly from the embedding vector, which, combined with a restrictive donor rule, i.e., a high threshold value, enticed the model to learn a *wrong* relationship between the annotation depth and the propensity of PTMs on a specific protein. As a result, the incorporation of protein-level input ended up harming the model’s true performance, even though the benchmarks superficially seemed to have indicated the opposite. Therefore, the optimal protocol for building the training dataset is to remove the donor rule entirely and tolerate the lowered degree of confidence in the negative examples. Indeed, we show here that if trained under a setting of non-restrictive sampling of negative sites, a predictor that utilizes a protein-level input consistently outperforms the matched baseline lacking a protein-level input. The beneficial effects of the protein-level inputs were verified on all (8) PTM prediction tasks that we evaluated here, and on datasets of both human and murine origins.

## Results

### The donor rule leaves shallow proteins without negatives

We analyzed the eight residue-level tasks released with DeepMVP [4]: phosphorylation (S/T and Y), acetylation (K), methylation (K/R and R), sumoylation (K), ubiquitination (K) and N-glycosylation (N). Each candidate residue is a site, and annotated sites are the positives. Negatives are drawn from unannotated candidates, but only on donor proteins, which carry at least ten annotated sites of the merged modification type (see Methods). The merged type pools S, T and Y sites for phosphorylation and K and R sites for methylation. We call the number of distinct annotated positions of the merged type on a protein its “annotation depth”. A protein with annotation depth below ten contributes to positive labels but no negative labels, so all of its retained sites are positives (Fig. 1a). We call such a protein “pure-positive”. In the training data of the DeepMVP study (see Methods), pure-positive proteins hold a significant portion (2.4–38.3%, depending on the task) of all training examples (Fig. 1b).

**Fig. 1.**
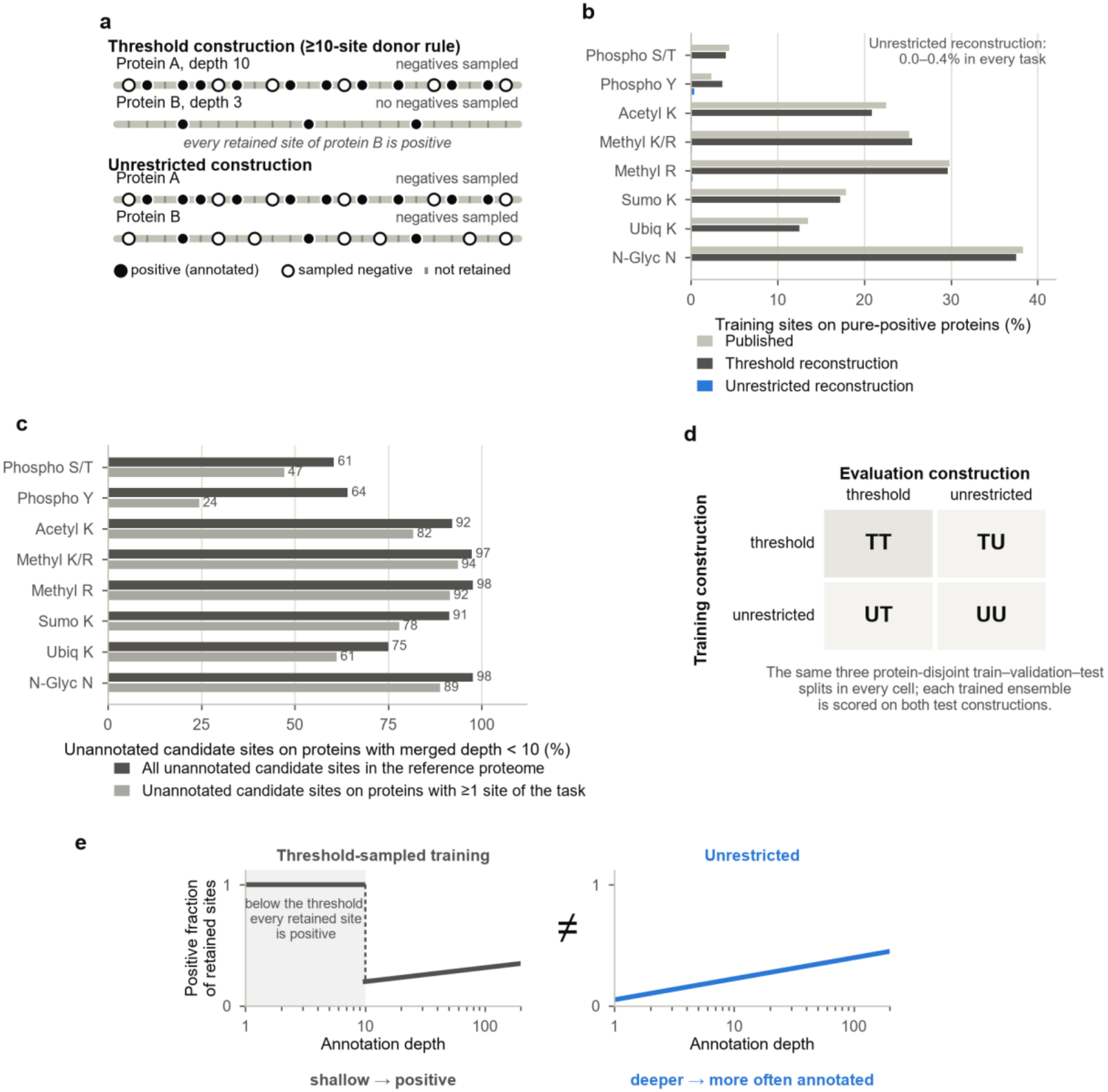
The donor rule and the 2 × 2 design. **a**, Under the donor rule, a protein carrying fewer annotated sites of the merged modification type than the threshold contributes positives but no negatives, so all of its retained sites are positive (protein B, depth 3). A protein at or above the threshold contributes both (protein A, depth 10). Without the threshold, negatives are sampled from both proteins. **b,** Share of training sites on pure-positive proteins per task, in the published data (earlier release; 2.4–38.3%), in our reconstruction with the ten-site threshold (within 1.6 percentage points of the published value in every task) and in the reconstruction without it (0.0–0.4%). Both reconstructions use identical positives and reference sequences. **c,** Share of unannotated candidate sites (candidate residues minus annotated sites of the task) that lie on proteins whose merged annotation depth is below 10, over the whole reference proteome (Swiss-Prot human, 20,413 sequences; 61–98%) and over proteins carrying at least one site of the task (24–94%). Unannotated sites are not confirmed negatives. A threshold-sampled test contains no negatives from these proteins, although it can contain their positives. Depth is taken from the unrestricted reconstruction. **d,** The 2 × 2 design. Each trained ensemble is scored on both test constructions, and all four cells use the same three protein-disjoint train–validation–test splits; which proteins a partition contains can still differ between constructions. Cells are named by training construction, then test construction (T, threshold-sampled; U, unrestricted). **e,** Schematic of what each construction associates with annotation depth. Under the donor rule every retained site of a protein below the threshold is positive, so the shallowest proteins have the highest positive fraction; without the rule, the positive fraction rises with depth in seven of eight tasks (Fig. 3a). These are annotation rates, not modification rates.

To evaluate the impact of this threshold-sampling rule, we rebuilt the dataset, keeping the original positive labels and the same human reference sequences, changing only how negatives are drawn (see Methods). The unrestricted reconstruction draws negatives from every protein carrying at least one annotated site of the task. There, pure-positive proteins largely disappeared from the training dataset (Fig. 1b and Supplementary Table 1).

We crossed the two constructions in a 2 × 2 design (Fig. 1d). We generated three protein-disjoint train–validation–test splits. Within each split, the assignment of proteins to the training, validation, and test partitions was shared across tasks and constructions, so no test protein appears in training (Methods). The assignment is shared, but which proteins a partition contains still differs between tasks, and between constructions where the donor rule changes how sites are labeled. In each split we trained a predictor model with the published architecture [4], which uses peptide sequence as the sole model input. In addition, we also trained enriched models, where the inputs are composites of peptide sequence combined with one protein-level feature. The features were either a node2vec embedding [14] of the STRING protein interaction network [15], or frozen, mean-pooled embeddings from protein language models (ESM-2 [10] and ProtT5 [16]). In any case, the protein feature is one vector per protein, copied to every candidate PTM site drawn from that protein. We quantify a protein feature’s contribution by computing the change in the area under the receiver operating characteristic curve (AUROC) or the precision–recall curve (AUPRC), in comparison to the sequence-only baseline model. Contributions compare model ensembles of equal size. Each trained ensemble was scored on both test constructions. We name the four cells by training construction and then test construction: TT, TU, UT and UU, where T is threshold-sampled and U unrestricted. To ensure that a trained model indeed learns the biological information carried by the protein feature, instead of simply remembering, we also ran control experiments in which each feature was permuted across proteins and the model retrained.

It is worth noting that a protein-disjoint split is critical for the experiments. For example, under the site-level split, a trivial toy model that reads no peptide sequence and simply returns each protein’s positive rate (number of PTM sites / number of candidate sites) reaches AUROCs of 0.77–0.96 (Supplementary Note 1). A model built this way simply remembers each protein’s feature vector and has no use for any unseen proteins.

### The same models gain or lose depending on how negatives are drawn

Acetylation K with ESM-2 shows the effects in a single task (Fig. 2a). We trained the sequence-only and the ESM-2 models on the threshold-sampled construction. On the threshold-sampled test set, adding ESM-2 raised AUROC by 0.025 and AUPRC by 0.062. On the unrestricted test set, the same model lost 0.178 AUROC and 0.196 AUPRC. The two test sets draw their negatives from different proteins, and their positive rates differ (40% against 17%), which affects AUPRC directly. We therefore compare each model with the sequence-only model on the same test set rather than absolute values across test sets.

**Fig. 2.**
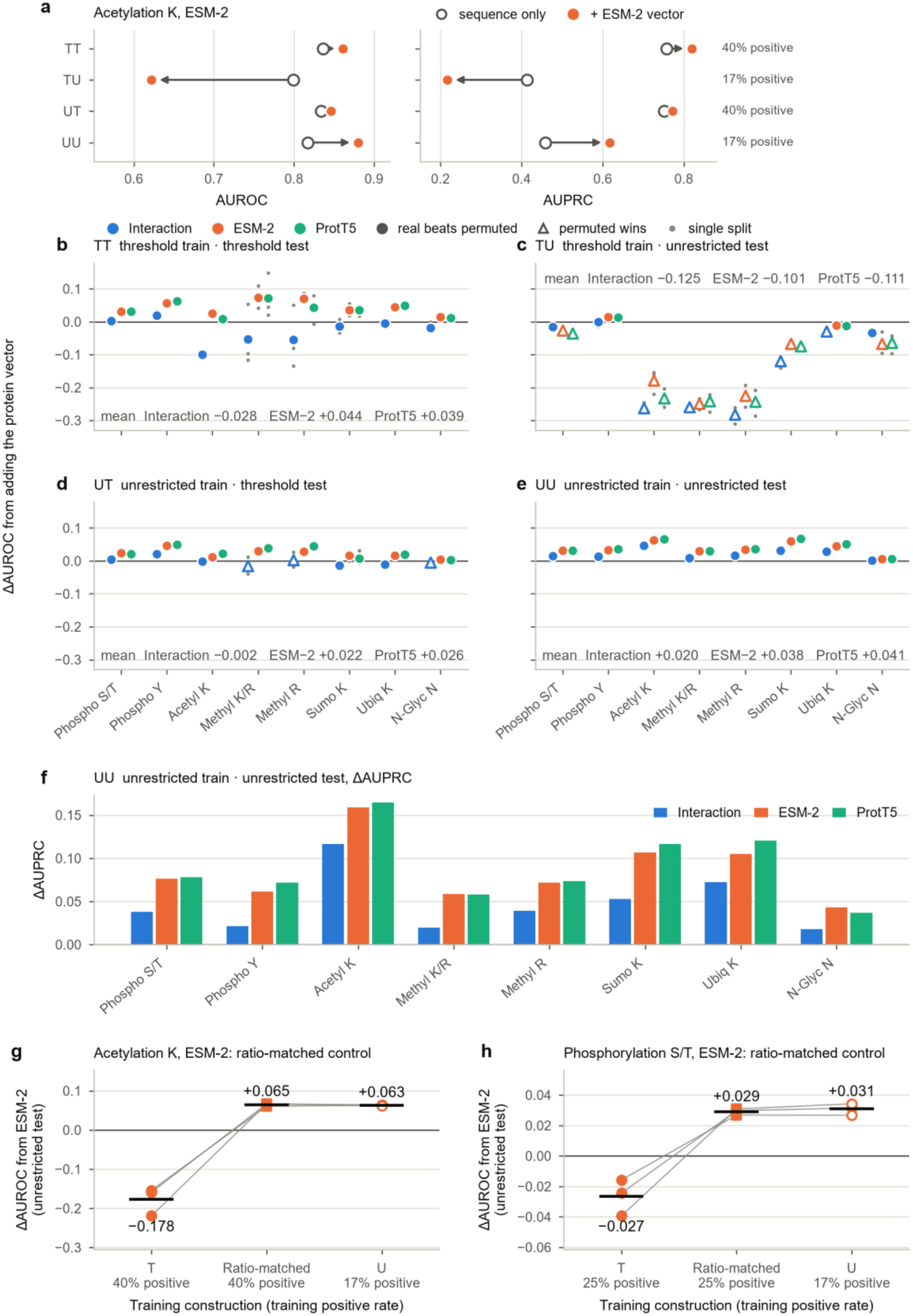
The donor rule reverses the measured contribution of protein-level features. **a**, Acetylation K with ESM-2: AUROC and AUPRC of the sequence-only model (open) and of the model with the ESM-2 vector added (filled) in each cell; means over three protein-disjoint splits. The positive rate of each test construction is shown on the right (40%, threshold-sampled; 17%, unrestricted). Compare the two models within a cell, not absolute values across cells. The same threshold-trained ensembles gain 0.025 AUROC and 0.062 AUPRC on the threshold-sampled test (TT) and lose 0.178 and 0.196 on the unrestricted test (TU). **b–e,** Change in AUROC from adding each protein-level vector, per task, in TT (b), TU (c), UT (d) and UU (e). Large markers are task means over three splits; small gray points are single splits. Marker shape compares task means and is not a significance test: a filled circle marks a task in which the real vector’s mean gain exceeds that of a permuted vector of the same shape, and an open triangle a task in which the permuted vector’s mean gain is larger. Cell means and counts, including the number of tasks whose bootstrap interval excludes zero, are in Table 1a; per-task intervals are in Supplementary Table 16. Threshold-sampled cells use our reconstruction of the threshold construction, not the released benchmark. **f,** Change in AUPRC in UU, per task: positive for every task and every vector (means +0.047 interaction, +0.085 ESM-2, +0.090 ProtT5). **g,h,** Ratio-matched control in acetylation K (g) and phosphorylation S/T (h), specified before it was run. Change in AUROC from adding ESM-2, on the unrestricted test, after training on threshold-sampled data (T), on ratio-matched data and on unrestricted data (U). The ratio-matched set has the same positives and the same number of negatives as the threshold-sampled set, drawn uniformly from the unrestricted negatives, so the two share the training positive rate (shown under each label) and the class weight of the loss. Each point is one protein-disjoint split, scored with the ensemble of two initializations; gray lines join the same split across training sets, and black bars, with the numbers beside them, are means over the three splits. The points show variation between splits and are not a significance test. Vertical scales differ between g and h. Values, training-set composition and permutation controls are in Supplementary Table 14.

**Table 1.**
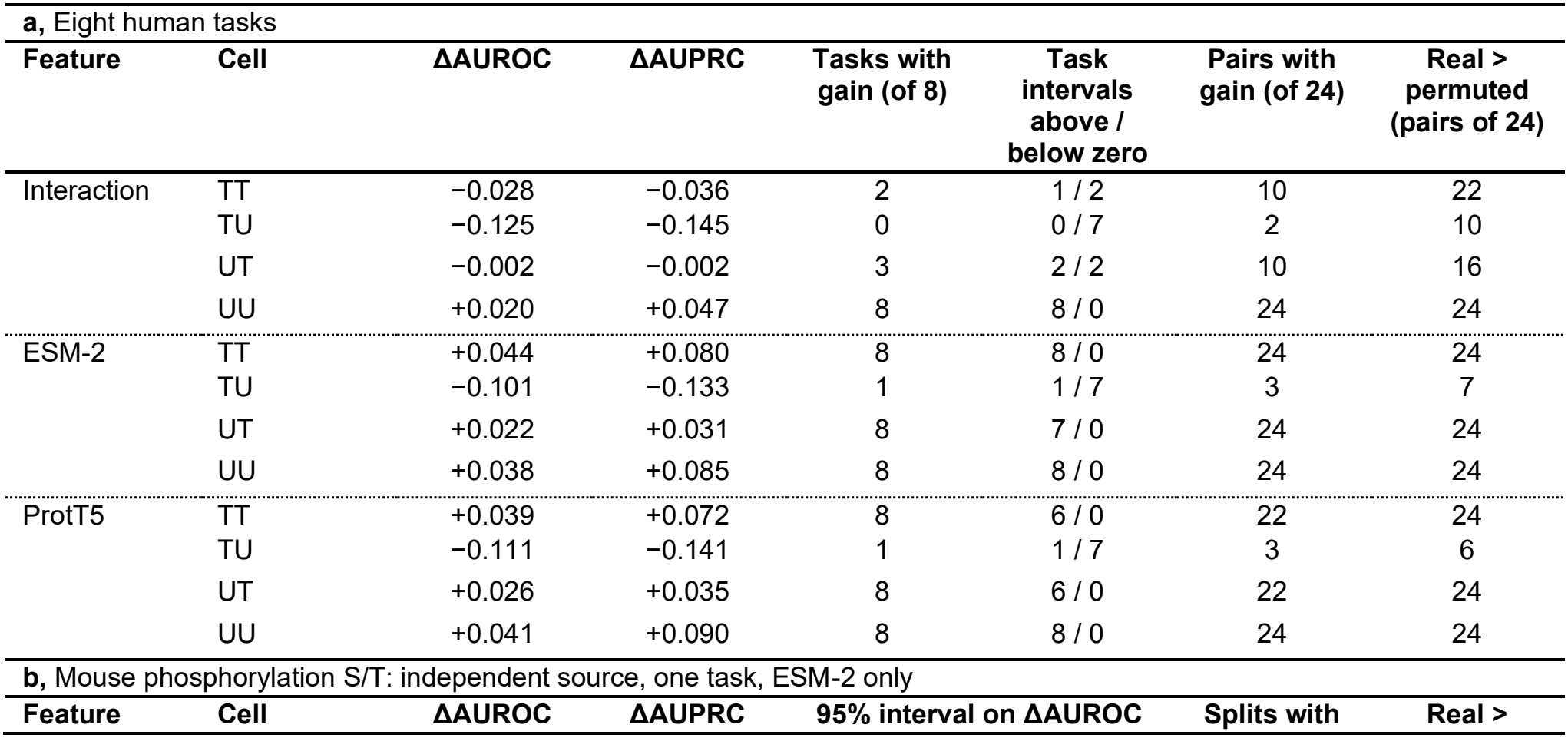
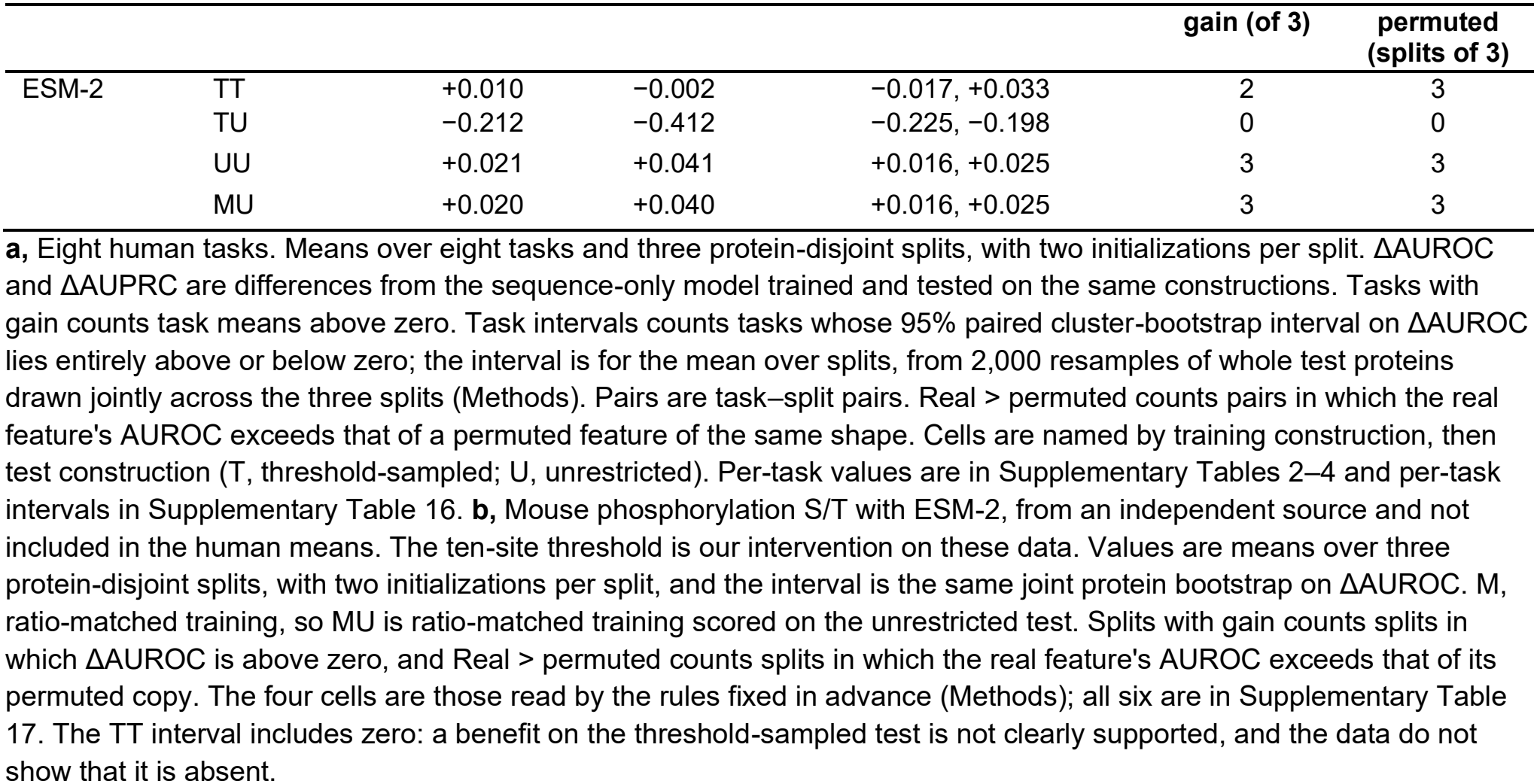
Contribution of protein-level features by training and test construction.

The pattern holds across tasks (Fig. 2b,c and Table 1a). In the TT cell, with threshold-sampled training and test, ESM-2 improved AUROC by 0.044 on average, in all eight tasks and in all 24 task–split pairs. In the TU cell, the same ensembles scored on the unrestricted test lost 0.101 on average, with a loss in seven of eight tasks. ProtT5 behaved the same way (Table 1a). For both language models, changing only the test construction changes the sign of the contribution. The interaction feature was already harmful in TT, in six of eight tasks, and more harmful in TU, in all eight. In methylation K/R, adding it after threshold training lowered AUROC on the unrestricted test from 0.74 to 0.48, below chance in all three splits and below its permuted copy (0.54), so the feature did not merely add noise. Because no test protein appears in training, none of these differences comes from proteins shared between the partitions. Per-task values are given in Supplementary Tables 2–4 and their bootstrap intervals in Supplementary Table 16.

Removing the threshold from training reverses the conclusion again (Fig. 2e,f). In the UU cell, with unrestricted training and test, all three features improved prediction in every task and in all 24 task–split pairs. Mean AUPRC rose by 0.047 with the interaction feature, 0.085 with ESM-2 and 0.090 with ProtT5. Each real feature also beats its permuted copy in all 24 pairs. Protein-level features therefore carry information that transfers to unseen proteins. On the unrestricted test, that benefit appeared in every task only after training without the threshold. Training without the threshold and testing with it (UT) gave smaller but still positive contributions (Fig. 2d).

A potential complication of the above experiments is the variable class ratio: the training positive rate is higher (up to 46.4%) in threshold-sampled (T) construction than the unthresholded (U) construction (at most 23.2%), which may change how a model uses the added feature. We therefore added a ratio-matched control in the acetylation (K) task and phosphorylation (S/T). A third training set kept the positives and drew exactly as many negatives as the threshold-sampled set, uniformly from the unrestricted negatives; its validation set, used for early stopping, was built by the same rule (Supplementary Table 14). On the UU acetylation K task, adding ESM-2 had previously increased AUROC by +0.063. With a ratio-matched training set, we found an almost identical result (+0.065) (Fig. 2g). Similarly, in the phosphorylation S/T task, the effects on AUROC are +0.029 with ratio-matched training and +0.031 without (Fig. 2h). Therefore, differences in class ratio and training-set size alone do not explain the change in sign of the ESM-2 contribution.

Combined, the findings point to a general difficulty in evaluating biological models – the ground truth is often incomplete. In our case, how to select negative examples is largely a judgment call because experiments only confirm the positives. Naively, one might consider the T construction to be preferred, due to the higher confidence in the negative examples. In the following sections, we present evidence that this may not be correct.

### The protein feature can negatively impact the model in the TT setting

The above results showed that the model performs better in the TT setting with a protein feature. If this result was indeed biological, we would expect the conclusion to hold for other relevant protein features. We found this to be not true. We tested using a protein feature of 128-dimensional node2vec embedding [14] of the STRING physical interaction network [15], which represents each protein by its neighborhood in that network (Methods). Such a feature encodes knowledge regarding protein-protein interaction. Whereas the language-model feature, ESM-2, improved AUROC by 0.044 on average (Table 1a), the node2vec interaction feature did the opposite: it lowered AUROC by 0.028 and AUPRC by 0.036, with a loss in six of eight tasks; the 95% bootstrap interval on ΔAUROC lay below zero in two tasks and above zero in one (Table 1a and Supplementary Table 16).

It is worth noting that node2vec features are not uninformative. In TT the real feature outperformed its permuted copy in 22 of 24 task–split pairs, and after unrestricted training and testing the same vectors improved prediction in every task (UU; Table 1a). In TT, the model therefore uses information specific to each protein, and that use lowers accuracy. The size of the harm also tracked the share of pure-positive proteins: across seven tasks, the interaction feature’s ΔAUROC in TT fell as the pure-positive share of the threshold-sampled test partition rose (rank correlation −0.89, p = 0.012; Supplementary Fig. 3), a relation examined below. After training without the threshold, its average contribution on the threshold-sampled test was close to zero (UT, −0.002).

This harm does not depend on which test construction is preferred. A user who trusts the threshold-sampled test because its negatives are thought to be more reliable would still find that adding this feature lowers accuracy on that test. The threshold-sampled cells use our reconstruction; on the released benchmark, which also keeps the rule, the interaction feature gave no detectable benefit (see “Checks inside the benchmark fail to detect the reversal”).

### Threshold training links scores to annotation depth

Why should one donor rule reverse a feature’s contribution? Under the threshold, a protein’s labels depend on its “annotation depth”: below ten, every retained site is positive. Without the threshold, the dependence runs the other way (Fig. 1e). In the unrestricted reconstruction, more deeply annotated proteins have a higher positive fraction among their retained sites, in seven of eight tasks (Fig. 3a). Phosphorylation Y is the exception, because its merged depth counts S and T annotations that say little about Y sites. These fractions are annotation rates, not modification rates. Still, the two constructions teach opposite relationships between depth and label. A feature that encodes depth could carry either relationship to an unseen protein. We tested four links in this argument.

**Fig. 3.**
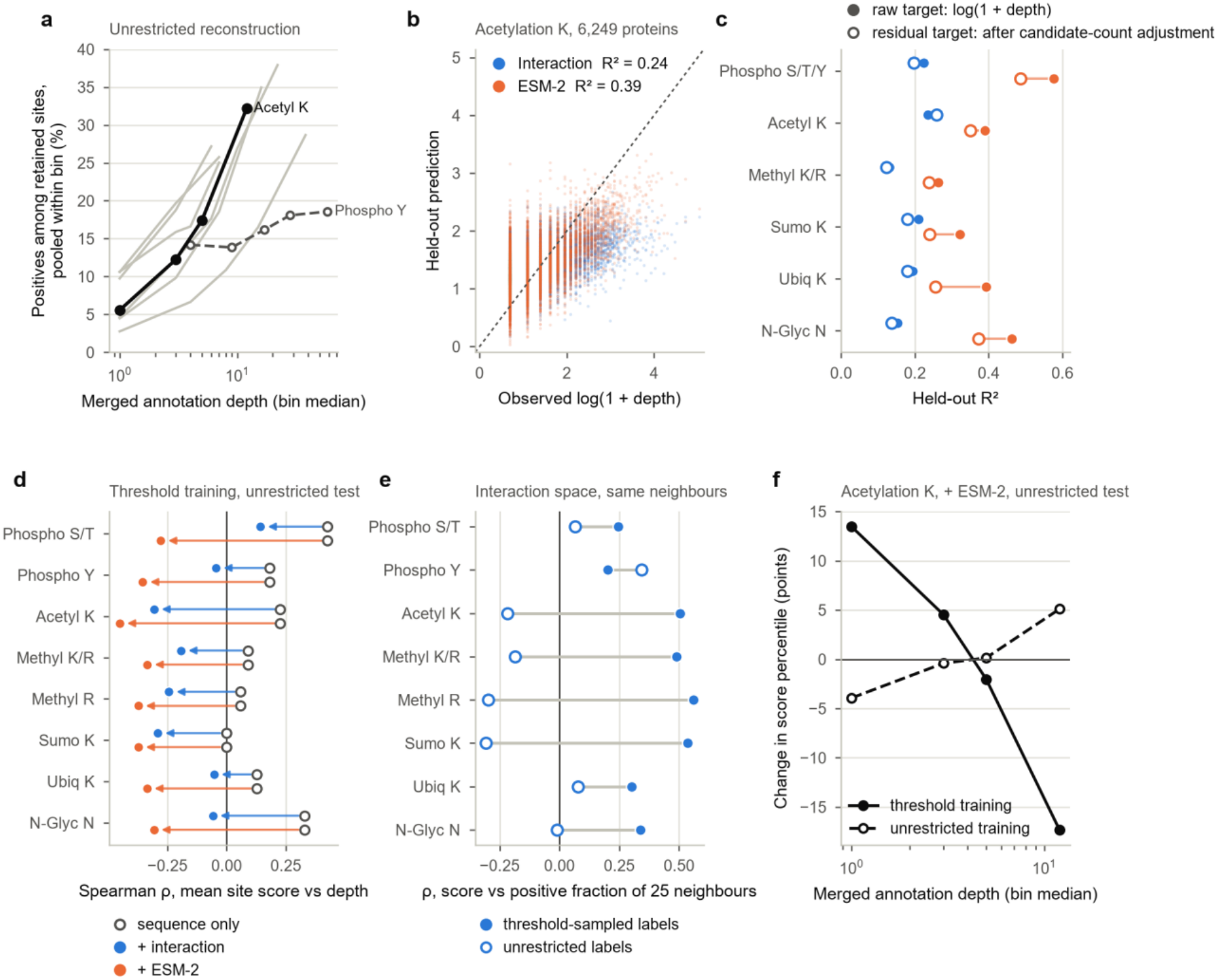
Observations consistent with a sampling-induced association between scores and annotation depth. **a**, Positive share of retained sites by merged-depth bin, pooled over all sites in each bin (site-weighted), unrestricted reconstruction; acetylation K in black, phosphorylation Y dashed, other tasks gray. These are annotation rates, not modification rates. Weighting proteins equally instead, the rank correlation between each protein’s positive fraction and its depth is 0.33–0.76 in seven tasks and −0.002 in phosphorylation Y. **b,** Held-out prediction of log(1 + merged depth) from each vector by ridge regression, acetylation K (6,249 proteins). R² is the mean over five held-out folds, with the same proteins and folds for both feature families. **c,** Held-out R² in six merged modification types for two targets: log(1 + depth) (filled) and the residual after removing a linear prediction from log(1 + full-sequence candidate count), fitted within each training fold (open). Residual R² is not a fraction of raw R². **d,** Spearman correlation between each test protein’s mean site score and its merged depth, for the sequence-only model (open) and with each vector added (filled); threshold-sampled training, unrestricted test, mean over three splits. **e,** Correlation between the augmented model’s protein-level scores and the positive fraction of each test protein’s 25 nearest training proteins in interaction space. Neighbors and the eligible training pool are fixed; only the label source changes (threshold-sampled, filled; unrestricted, open). Threshold-sampled training. **f,** Change in mean score percentile from adding ESM-2, by merged-depth bin, acetylation K, unrestricted test, after threshold-sampled (solid) and unrestricted (dashed) training. Ranks are computed within splits before averaging; all tasks are shown in Supplementary Fig. 1.

First, the feature vectors predict annotation depth. Ridge regression predicted log(1 + depth) from each vector on held-out proteins in six merged modification types (Fig. 3b,c). Both vectors predicted depth in every type, and ESM-2 did so more accurately, with held-out R² of 0.26–0.58 against 0.13–0.24 for the interaction embedding. Part of this could reflect protein size, because larger proteins have more candidate residues that can be annotated. We therefore removed a linear prediction from the candidate count within each training fold. Both vectors still predicted the remaining variation (Fig. 3c and Supplementary Table 5), although this linear probe neither excludes other effects of length or composition nor shows how the site predictor uses the information.

Second, threshold-trained features move scores towards shallowly annotated proteins. We correlated each test protein’s mean site score with its depth on the unrestricted test (Fig. 3d). For the sequence-only model, this correlation was positive in seven tasks. Adding a threshold-trained feature lowered it in all eight tasks for both feature families and made it negative in 15 of 16 comparisons. In acetylation K, for example, it fell from +0.23 to −0.45 with ESM-2. Site rankings moved the same way (Fig. 3f). In acetylation K, threshold-trained ESM-2 raised sites in the shallowest depth bin by 13.5 percentile points and lowered those in the deepest bin by 17.3 points. Yet positives were far more common in the deepest bin, at 32.2% of its sites against 5.6% in the shallowest. Unrestricted training reversed both shifts. Across tasks, threshold training raised the shallowest bin and lowered the deepest in all eight. Unrestricted training reversed this contrast in four tasks and nearly removed it in three more, while phosphorylation Y kept part of it. The contrast persisted within the strata of candidate count (Supplementary Fig. 1 and Supplementary Note 2). In a worked example from acetylation K, adding the interaction feature after threshold training moved scores on the unrestricted test apart between proteins and together within them (Supplementary Fig. 4a).

Third, scores follow the labels that threshold sampling gives to similar training proteins. For each test protein, we averaged the positive fraction of its 25 nearest training proteins in feature space. With threshold-sampled labels, this neighbor average correlated positively with the augmented model’s scores in every task, in both feature spaces (Fig. 3e). We then kept the same interaction-space neighbors and replaced only their labels with unrestricted ones. The correlation became negative in four tasks, near zero in one, and stayed positive in three. In acetylation K it moved from +0.50 to −0.22. In ESM-2 feature space the relabeled correlations varied in sign across tasks. Because these correlations relate fixed predictions to neighboring labels, they describe what the scores track, not how the network computes them.

Fourth, if pure-positive proteins drive the effect, its size should scale with their share. We compared tasks by the pure-positive share of their threshold-sampled test partition, a property of each task. After threshold training, the interaction feature’s ΔAUROC fell as this share rose (Supplementary Fig. 3). Across seven tasks, the rank correlation was −0.89 on the threshold-sampled test (TT; exact permutation p = 0.012) and −0.96 on the unrestricted test (TU; p = 0.003); after unrestricted training and testing (UU), no association was detected (+0.14, p = 0.78). We set N-glycosylation aside throughout, because its sequence-only AUROC on the unrestricted test is 0.96, which leaves little room for any feature (Supplementary Note 3 and Supplementary Fig. 2). Including it gives −0.79 in TT and −0.74 in TU (p = 0.028 and 0.046). For ESM-2, the TU correlation was −0.93 (p = 0.007).

Together, these observations are consistent with threshold-trained models using depth-related information to favor shallowly annotated proteins. They do not establish annotation depth as the only information used.

### Synthetic data reproduced the effect matrices quantitatively

To quantitatively verify that the effects we had seen in the last section are indeed sufficient to explain the T/U effects matrix observed earlier, we built a generative model with no sequence, structure or biological content, and fitted it with a small multilayer perceptron rather than the architecture used above (Methods). Items are grouped into entities, and each entity has a latent propensity that sets how often its items are positive. An entity-constant feature encodes that propensity with adjustable fidelity, which we measured as for the real features, by the ridge R² from the feature to log depth. Negatives are drawn either from all entities or only from entities carrying at least T positives, and splits are entity-disjoint.

Negatives were drawn with a target of five per positive. At T = 10 the donor pool fell short of that target, so the training positive rate was about 56%, against 25% without a threshold. In addition, 24.9% of training items lay on pure-positive entities, within the range of the real tasks.

The simulation reproduced the reversal (Fig. 4a). Without a threshold, the feature’s contribution on negatives drawn without a threshold rose with fidelity and became positive. At T = 10 and T = 20 it was negative at every fidelity and became more negative as fidelity rose. At T = 20 the feature was harmful even at the lowest fidelity (−0.124 at R² = 0.006), as was a permuted copy at every fidelity (−0.096 to −0.126). The further harm as fidelity rose is absent from the permuted copy, so it comes from the information the feature carries (Supplementary Note 4). The donor rule thus reversed the relationship between how well the feature encodes propensity and how much it helps. The change in score–depth correlation followed the same pattern (Fig. 4b). From a fidelity of about R² = 0.1 upwards, contributions were positive for T ≤ 5 and negative for T = 10 and 20. At lower fidelities, every threshold below ten gave values near zero. One feature of the language models was not reproduced: at T = 10 the synthetic feature was also harmful on threshold-drawn negatives, as the interaction embedding is in TT. The simulation thus shows that the donor rule, without any biological content, can reverse the contribution of an entity-constant feature. It does not show that the rule can keep that contribution positive on its own negatives. These thresholds describe this simulation, not general critical values (Supplementary Note 4).

**Fig. 4.**
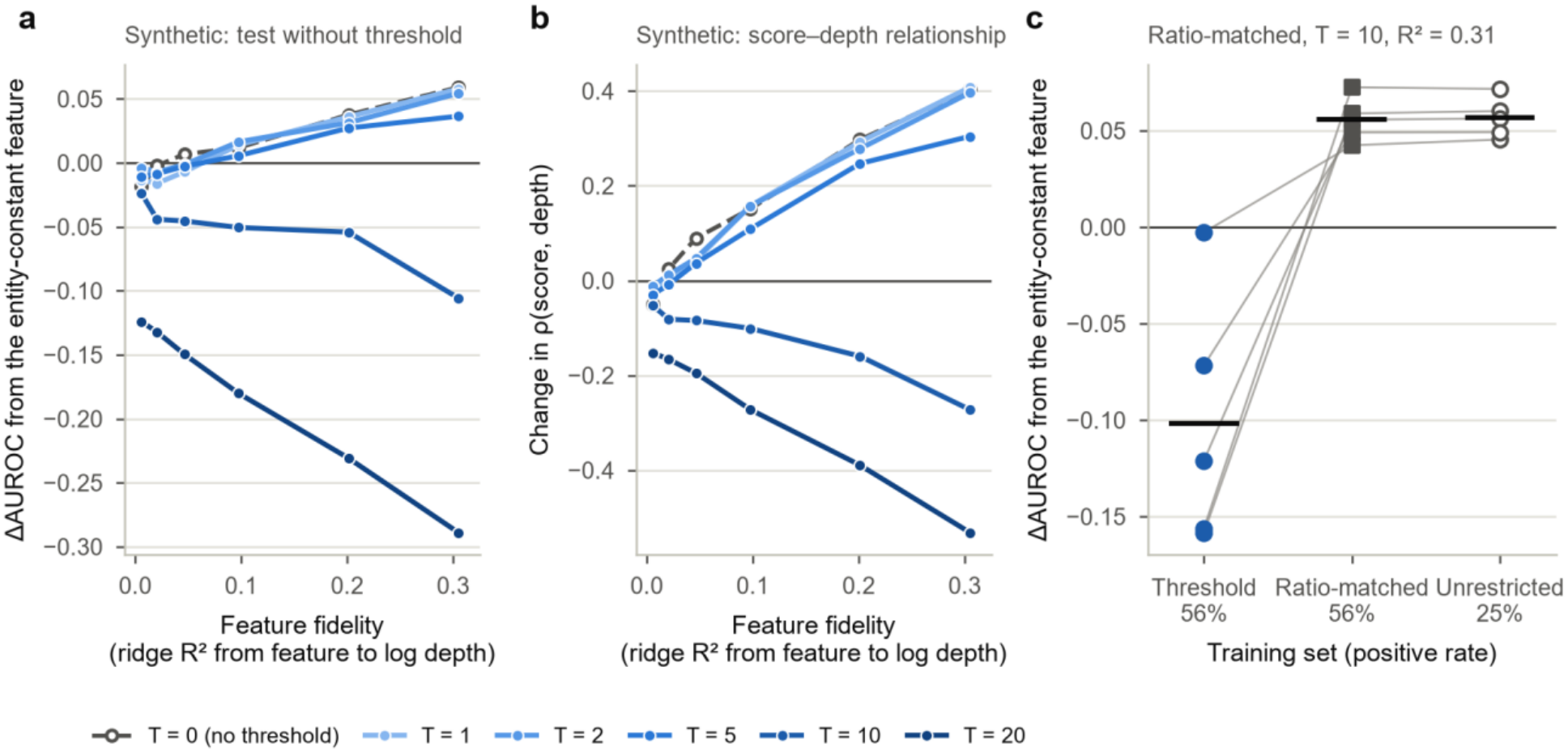
The reversal in a synthetic system, and a ratio-matched control. **a**, A generative model with no biological content. Items are grouped into entities; each entity has a latent propensity z that sets how often its items are positive, and therefore how many positives it has. An entity-constant feature encodes z with controllable fidelity, measured as the ridge R² from the feature to log depth. Negatives are drawn only from entities carrying at least T positives (T = 0, no threshold, dashed); splits are entity-disjoint. Shown is the change in AUROC from adding the feature, on negatives drawn without a threshold; means over three replicate populations of 6,000 entities. From a fidelity of about R² = 0.1 upwards, contributions are positive for T ≤ 5 and negative for T = 10 and 20; at lower fidelity, every threshold below 10 gives values near zero. These are properties of this simulation, not general critical values. **b,** Changes in the rank correlation between predicted score and depth on adding the feature, over the same settings. **c,** Ratio-matched control at T = 10 and the highest fidelity of a (measured R² = 0.31), specified before it was run. Change in AUROC from adding the feature, on negatives drawn without a threshold, after training on threshold-sampled data, on ratio-matched data and on unrestricted data. The ratio-matched set has the same positives and the same number of negatives as the threshold-sampled set, drawn from all training entities, so both have a positive rate of 56% (unrestricted, 25%); 24.9% of threshold-sampled and 1.7% of ratio-matched training items lie on pure-positive entities. Gray lines join the five replicate populations; black bars are means.

We then applied the same ratio-matched control in the simulation, which has no biological content and in which the threshold also raised the training positive rate. Its single point was fixed before it was run: T = 10 at the highest fidelity of the scan (measured R² = 0.31), in five replicate populations (Methods). A third training set kept every training positive and exactly as many negatives as the threshold-sampled set, but drew them uniformly from all training entities. It matched the threshold-sampled set in positives, negatives and positive rate, and differed from it in which entities supplied the negatives. On negatives drawn without a threshold, the feature changed AUROC by −0.102 after threshold-sampled training (−0.158 to −0.003 across populations), by +0.056 after matched training (+0.042 to +0.073) and by +0.057 after unrestricted training (Fig. 4c). Matched training exceeded threshold-sampled training in all five populations, and after matched training the real feature beat its permuted copy in all five. Matched and unrestricted training differed by at most 0.003 in any population. In the simulation, therefore, matching the class ratio and the training-set size did not remove the reversal. Relative to unrestricted training, matched training changed the class ratio, the training-set size and the coverage of negatives together, so the similarity of the two does not apportion the effect among them (Supplementary Note 4).

### Checks inside the benchmark fail to detect the reversal

Two questions remain: why checks within a threshold-sampled benchmark do not reveal the reversal, and whether positives missing from the unrestricted test could explain the harm. The TT cell, in which training and test are both threshold-sampled, is what a user of a threshold-sampled benchmark sees after adding a language-model feature. Three checks pass there: the bootstrap interval, the permutation control and the dose–response check of the previous section. For ESM-2, the bootstrap 95% interval on ΔAUROC lies above zero in all eight tasks. The real feature beats its permuted copy in all 24 task–split pairs. No association between its contribution and the pure-positive share was detected (ρ = +0.36, p = 0.44, seven tasks; ρ = 0.00 for ProtT5). Each check compares models on negatives drawn under the rule being tested, so none reaches the candidate sites the rule removes. On the unrestricted test, the permuted copy beats the real ESM-2 feature in six of eight tasks.

We also ran the checks on the current DeepMVP release, which splits by protein and keeps the donor rule, to see what they show on a released benchmark rather than on our reconstruction. That release was built for sequence-based prediction, not for evaluating protein-level features. On it, the interaction feature gave no detectable benefit, and a permuted copy lowered AUROC by 0.066 on average (Supplementary Note 5 and Supplementary Table 6). On average, the sequence-only model therefore ranked first, the real feature second and the permuted copy last, as for the interaction feature in TT. As in any benchmark built under the rule, there is no unrestricted test, so these checks cannot show whether the feature transfers.

Finally, the unannotated candidates sampled into the unrestricted test are treated as negatives, and some of them may be unobserved positives. Missing positives may concentrate on shallowly annotated proteins, where threshold-trained features raise scores. If so, part of the harm on the unrestricted test (TU) would be correct predictions scored as errors. We therefore re-scored the fixed predictions under a family of label imputations indexed by α (Supplementary Note 6 and Supplementary Table 7). At α = 1 annotation is treated as complete. At α = 0 the whole observed relationship between depth and positive rate is attributed to study bias, that is, to positives missing from shallow proteins. Even at α = 0, 43% of the mean harm remained for ESM-2 and 54% for the interaction feature. Five and six of eight tasks, respectively, stayed negative (Supplementary Fig. 5). This is a sensitivity analysis under one model, not a bound over all mechanisms of missing labels. A direct but partial check points the same way. Depending on the task, 0.1–14.8% of the unrestricted test negatives are recorded as sites in UniProt, CPLM or PhosphoSitePlus. Relabeling them as positives changed the mean ESM-2 ΔAUROC from −0.101 to −0.099, and seven of eight tasks stayed negative (Supplementary Note 6 and Supplementary Table 15). Negatives on well-studied proteins are recorded more often, and in six of eight tasks ESM-2 placed the recorded negatives lower among all negatives than the sequence-only model did, not higher.

### Evaluation on murine proteome

The eight tasks come from one benchmark and one organism, so they are not independent tests of the effect. We therefore imposed the same donor rule on an independent source: phosphorylation S/T sites recorded in 41 mouse tissues by a different laboratory [17]. Threshold-sampled, unrestricted and ratio-matched constructions, splits and training followed the human experiments, with ESM-2 as the only feature, and the design and its reading were fixed before any site was mapped (Methods). Pure-positive proteins held 14.7% of the threshold-sampled training sites, against 3.9% in human phosphorylation S/T. Because the harm in TU grew with the pure-positive share across the human tasks (see above), the design predicted, before training, a larger harm than in human phosphorylation S/T.

On the same unrestricted test, adding ESM-2 changed AUROC by −0.212 (95% interval −0.225 to −0.198) after threshold-sampled training and by +0.021 (+0.016 to +0.025) after unrestricted training, with these signs in all three splits (Table 1b and Supplementary Table 17). As predicted, the harm was larger than in human phosphorylation S/T (−0.027). After ratio-matched training the change was +0.020 (+0.016 to +0.025), positive in all three splits and within 0.005 of the unrestricted value in each. After the class ratio and training-set size were matched, a change in which proteins supplied the negatives was therefore still accompanied by a reversal of the contribution; class ratio and training-set size are not sufficient on their own to explain the difference. On the threshold-sampled test, the contribution after threshold-sampled training was +0.010 (−0.017 to +0.033), positive in two of three splits. The benefit inside the benchmark that was clear in all eight human tasks was therefore not clearly supported in mouse; because the interval includes zero, the data do not show that the benefit is absent either. The mouse data replicated the effect of the training construction on an independent source. They are not a full replication of the human pattern (Supplementary Note 9).

## Discussion

One sampling rule produced two distortions. For the language-model features, the sign changed between the two test constructions: the same trained ensembles gained 0.044 AUROC on negatives drawn under the rule and lost 0.101 on negatives drawn without it. A reader who trains and tests within such a benchmark would record a benefit that does not hold on the unrestricted test, which includes negatives from proteins excluded by the donor rule. For the interaction feature, the sign changed between the two training constructions. It was harmful on both tests while the threshold shaped training, and beneficial in every task once the threshold was removed. A gain was thus reported where the model had none, and withheld where it had one. On an independent mouse source, the change of sign between training constructions recurred for ESM-2, also after ratio matching, whereas a benefit on the threshold-sampled test was not clearly supported. For a user, the sign decides whether protein-context features are added to a predictor, how candidate sites on a new protein are ranked and which sites are taken forward for validation.

Annotation count is a known confounder in network biology. The number of annotations a gene carries predicts its function on its own, is encoded in interaction and co-expression networks, and propagates into guilt-by-association predictions [18]. Better-studied proteins carry more annotations and more recorded interaction partners, to the extent that the degree distribution of an aggregated interactome may partly reflect how it was measured [19–21]. Size and composition have likewise been associated with characterization status in an embedding study [22]. This confounder is ordinarily mild. We show that one dataset-construction choice makes it nearly label-determining, and that this changes the direction of what a model learns.

A model that exploits a correlation that does not transfer is an instance of shortcut learning [23]. What is specific here is that the shortcut and the transferable relationship point in opposite directions. Removing the rule from training therefore turned a loss into a gain rather than lowering an inflated score: on the same unrestricted test, the ESM-2 contribution went from −0.101 to +0.038. Audits of leakage in adjacent prediction problems report inflated performance that falls once the leakage is removed, and negative-sampling choices are known to interact with network topology in interaction prediction [24–26]. In protein–protein interaction prediction, shortcuts from taxonomy and functional relatedness persist after protein overlap between training and test sets is removed [27], and the architecture that ranks first changes with how negatives are constructed [28]. We are not aware of a previous report that the sign of a feature’s contribution reverses with how negatives are drawn.

The reversal also explains why existing safeguards missed it. A protein-disjoint split removes lookup by protein identity but not the training signal. Leakage checklists [11] are evaluated on a test partition. When that partition is built under the rule in question, a feature that does not transfer can pass label-based items. Here it passed all three that we ran: the bootstrap interval, the permutation control and the dose–response check.

The donor rule is a choice rather than a necessity, and the field is divided on it. MusiteDeep [5] draws negatives from every candidate residue of every sequence it holds. In its training data, 0.0% of candidate sites lie on label-homogeneous proteins (proteins whose sites there all carry one label), against 4.4–40.8% in the release examined here (Supplementary Table 8). Restricted sampling is already known to leave a sequence-level artifact: negatives inherit protease-specific composition from tryptic digestion, which a sequence model can learn [6]. A protein-constant input raises a different question: the same protein-level information is supplied to every site of a protein and does not change with the local sequence. Requiring a single annotated site, as in the datasets analyzed by Zuallaert et al. [6], already produces homogeneous proteins; their sequence-level artifact and the protein-level one described here can coexist and need different corrections. CLASPP [29] selects negatives at the level of sites rather than proteins, in three tiers: hard, medium and easy. Its easy negatives, randomly sampled windows, are required to differ from every site recorded in dbPTM by a Hamming distance of at least seven. Whether reported gains from protein-level features follow this divide cannot be settled from one comparison. It can be measured wherever labeled training data are released, which is not everywhere: PhosIDN [7], which also combines sequence with interaction information, distributes code and weights but not the labels it reads.

These results argue for building training data without the donor rule. Which construction should be used for evaluation is a separate and unresolved question: the threshold-sampled test has negatives thought to be more reliable, while the unrestricted test covers proteins the rule excludes. Whether the threshold reduces label noise in training was not measured here, but on this benchmark any such gain did not outweigh its cost: models trained without it scored higher on unrestricted negatives in every task, with and without each feature. How much noise the unrestricted negatives add depends on the negative-to-positive ratio and on how many unannotated candidates are in fact modified, so the balance may differ elsewhere. Three checks follow from the analysis. First, report the share of training sites on pure-positive and on label-homogeneous proteins. Second, report the share of unannotated candidate sites that lie on proteins below the threshold; it needs only candidate counts and annotation depth, so a builder can compute it while choosing the threshold. Third, evaluate the feature, with its permutation control, on both constructions. The first two are cheap. The third requires rebuilding the negatives, and it is the one that revealed the reversal here.

Several limitations bear on interpretation. The eight tasks are not independent units: every methylation R site is also a site of the methylation K/R task. Counting the two methylation tasks once shifts the reported means by 4–17% without changing any sign. We examined one architecture and frozen, mean-pooled language-model embeddings, and a second organism only for phosphorylation S/T with ESM-2. In mouse the benefit on the threshold-sampled test was not clearly supported, so a benefit inside a threshold-sampled benchmark rests on the human tasks alone. Fine-tuned models and site-level representations were not tested, so the results apply to features that are constant within a protein. A fine-tuned model whose output is pooled over the whole sequence also gives such a feature, but whether it behaves like the frozen embeddings is untested. In the real tasks the class ratio changed together with the donor proteins. We matched it in two of the eight human tasks and in mouse phosphorylation S/T, with ESM-2 only, and in the simulation. The real models were trained only with the class-weighted loss of the main experiment, so unweighted training was not tested on real data.

Our splits are defined by sequence identity, while language models capture more remote homology. Two distance diagnostics do not support proximity to training proteins as the main explanation of the language-model result (Supplementary Note 7), but a structure-based partitioning would be a stronger control. Overlap between the pretraining data of language models and the evaluation data [30], and uneven sampling of the pretraining corpus [31], are further concerns we did not control. Finally, unannotated candidates are not confirmed negatives. Our sensitivity analyses cover one family of missing-label models and the sites recorded in three databases, which are most complete for well-studied proteins. A direct test would evaluate only residues covered by peptides observed in experiments that assayed the modification (Supplementary Note 6).

Negative-sampling artifacts have been documented in protein–protein interaction prediction [32] and in TCR–epitope binding [33], in each case after the affected methods had been adopted. The structure examined here has three parts: labels defined on items grouped into entities, negatives drawn by a rule that conditions on how many positives an entity carries, and a feature constant within an entity that encodes that number. The simulation satisfied these conditions and nothing else, and reproduced the reversal, also when the class ratio was matched. Wherever the three conditions hold, the same test applies: measure the feature’s contribution on negatives drawn without the rule. Protein-level context is a real source of information for modification site prediction. Whether a benchmark can show it depends on how its negatives were drawn.

## Methods

### Datasets

Two releases are available from the DeepMVP download page [4], and we analyzed both. The individually posted per-task .tsv files (file timestamps 2025-01-11; checksums in the accompanying repository) provide 31-residue windows with a site-level split and class-balanced test partitions. The archive all_data.tar.gz provides 61-residue windows with a protein-level split, natural class ratios, and test partitions filtered at 70%, 80% and 90% peptide identity to the training set; we use the 90% filter throughout. Both cover the same eight residue-level tasks and share 99.7% of their positive annotations. In the per-task files, the task labeled methylation K contains both K and R sites (39.1% and 60.9%), and methylation R is a subset of it. The authors confirmed that these files predate their final pipeline, in which the two are modeled separately (personal communication, July 2026). We therefore treat all_data.tar.gz as the current release and the per-task files as the earlier release. The donor rule is the same in both: label-homogeneous proteins hold 4.4–40.8% of training sites in the earlier release and 4.1–39.3% in the current one.

### Dataset reconstruction

To vary the donor rule while holding the rest of the construction fixed, we rebuilt all eight tasks from the same positive annotations and the same UniProt reference proteome [34] used to generate the released windows. The annotated residue matches the reference sequence at every annotated position in every task, with no missing proteins and no out-of-range positions, across 20,413 sequences.

Candidate negatives are every residue of the target type in every protein carrying at least one positive of the task, excluding annotated positives. The donor rule is a single parameter. With the threshold applied, donors are proteins carrying at least ten sites of the merged modification type; with it removed, they are proteins carrying at least one site of the task. Setting it to ten reproduces the published construction. The released data evaluate the threshold on the merged type: in the phosphorylation and methylation tasks, 100.0% of test negatives lie on proteins carrying at least ten sites of the merged type. Negatives were sampled uniformly at random with a target of five per positive, capped by the size of the candidate pool. With the threshold, the achieved ratio ranges from 1.15:1 to 5:1 across tasks, giving training positive rates of 16.7–46.4%. Without it, the target is reached in seven of eight tasks (the pools allow 3.3 to 33.5 negatives per positive), giving 16.7–23.2%. Following the original protocol, N-glycosylation negatives were not restricted to the sequon N-X-S/T (X ≠ P), to which the positives had been filtered. Unlike the original protocol, we did not exclude sites annotated in PhosphoSitePlus [35], UniProt [34] or PLMD [36] from the negative pool. This applies to both constructions, but because they draw negatives from different proteins, the share of such sites among their negatives need not be equal. Measured against UniProt, CPLM [37] and PhosphoSitePlus, the share of negatives recorded as sites is larger in the threshold-sampled construction in seven of eight tasks (Supplementary Note 6). The possible effect of this difference is examined in the sensitivity analyses below.

A protein is label-homogeneous in a partition when all of its sites carry one label, and pure-positive when that label is positive. The two coincide for proteins below the threshold. They differ in phosphorylation Y, where many proteins are homogeneous by chance, with only negative sites, because the threshold is evaluated on merged phosphorylation. We used the pure-positive share wherever the quantity of interest is what the donor rule controls.

### Annotation depth and coverage

The annotation depth of a protein is the number of unique annotated (accession, position) pairs of its merged modification group. Positions are taken from the unrestricted task files: S/T and Y for phosphorylation, and K/R and R for methylation, with the nested methylation R positions counted once. The other four groups use their task-specific positives. Depth is descriptive metadata and is not an input to the site predictors. Candidate count is the number of residues of the task’s type in the full reference sequence (S+T+Y for phosphorylation, K+R for methylation, K for acetylation, ubiquitination and sumoylation, and N for N-glycosylation), including annotated sites.

For coverage, the unannotated candidate sites of a protein are its candidate residues minus its annotated sites of the task. We report the share of these sites lying on proteins with merged depth below ten, over the whole reference proteome and over proteins carrying at least one site of the task.

### Protein-disjoint splits

All 16,336 proteins appearing in either reconstruction were clustered with CD-HIT v4.8.1 [38] at 40% sequence identity (-c 0.4 -n 2 -g 1 -d 0), yielding 11,692 clusters. We generated three independent train–validation–test splits. In each split, whole clusters were assigned to the training, validation or test partition by greedy accumulation over a shuffled cluster order until target site counts were met. Within a split, one assignment of proteins to partitions is shared by all eight tasks and both constructions, so no protein is in the training partition of one task and the test partition of another. Overall test fractions are 9.4–10.5%. For the two smallest tasks, N-glycosylation and methylation R, task-specific test fractions range from 7.6% to 14.9% and positive rates differ by up to 28 percentage points between splits. Because the human proteome is largely singleton at 40% identity, the clustering adds little beyond protein-level disjointness; we do not present it as homology-independent evaluation. Tooling for leakage-reduced splitting has since become available [39].

### Protein-level features

Interaction embeddings were produced by node2vec [14] on the STRING v12.0 [15] human physical subnetwork, retaining edges with combined scores ≥ 200. Embeddings are 128-dimensional, trained with walk length 80, 20 walks per node, window 10 and one epoch. The return and in-out parameters were selected without reference to modification labels (Supplementary Note 8). STRING identifiers were mapped to UniProt accessions with the UniProt ID mapping service, and unmapped proteins receive a zero vector in every condition.

Language-model features are frozen, mean-pooled ESM-2 650M embeddings [10] (1,280 dimensions) and ProtT5-XL-U50 embeddings [16] (1,024 dimensions), one vector per protein, covering all 16,336 proteins. Sequences longer than 1,022 residues were embedded in windows of 1,022 residues with 256-residue overlap, and pooled with weights proportional to the residues each window contributes. The same windowing was imposed on ProtT5 so that the two language-model features differ only in the encoder; ProtT5 weights were used in half precision. Input conventions and checks for representational collapse are given in Supplementary Note 8. Kinase–substrate features (605 dimensions, from GPS 5.0 [40], NetworKIN [41] and PhosphoPICK [42]) were used only for the permutation control on the earlier release (Supplementary Note 1).

### Models and training

The architecture follows the published design: three one-dimensional convolutional layers (512, 512 and 128 channels, kernel 5) with batch normalization, LeakyReLU and dropout 0.3, a bidirectional GRU with 50 units per direction, and a two-layer classifier head. Protein-level features enter through one dense layer producing a 128-dimensional projection, concatenated with the recurrent output. Models were implemented in PyTorch [43] and trained with Adam at a learning rate of 10⁻³, batch size 64, binary cross-entropy weighted by the training class ratio, and early stopping on validation AUROC (patience 10, at most 100 epochs).

For the protein-disjoint experiments we trained two initializations per cell in each of three splits. Eight tasks, two training constructions, three splits and seven feature conditions (a shared sequence-only baseline, and a real and a permuted arm for each of three features) give 336 ensembles, or 672 model fits. Every ensemble was scored on both test constructions. The ratio-matched control below adds 18 ensembles, or 36 fits, and the independent mouse dataset 27 ensembles, or 54 fits. Ensemble predictions use the interquartile-outlier-excluded mean of the original protocol, which reduces to a plain mean for two models. A gain is always the difference between two ensembles of equal size, because ensembling itself contributes substantially: under the published protocol, the ten-model ensemble improves on the mean single model by 0.015 AUROC. For the earlier release we reloaded the original ten-model ensembles, which reproduce the reported AUROC to within 0.005 in all 28 cells with a published value.

### Cross-evaluation and permutation control

Every trained ensemble was evaluated on the test partitions of both reconstructions. Within a split, each protein is assigned to the same partition in both, and the annotated positives are shared. The donor rule can still change which proteins are represented, especially when a merged-type donor carries no site of the residue-level task. No test protein appears in training under either construction. The threshold-sampled test partition retains 3.5–35.9% of its sites on proteins that are pure-positive within it, against 0.0–0.3% for the unrestricted one; this share is the task property used in the across-task correlations.

For the permutation control, protein-level vectors were permuted across proteins with a fixed seed, so that each protein receives another protein’s vector. This preserves the marginal distribution of the vectors, their constancy within a protein and the set of proteins without a vector; it destroys only the correspondence between a protein and its own descriptor. Models were retrained from scratch on the permuted features. We report the real and permuted contributions and their difference for every cell.

### Ratio-matched control

The ratio-matched control on real tasks was specified before it was run. It uses acetylation K and phosphorylation S/T, two tasks in which the threshold raised the training positive rate, and the ESM-2 feature. In both tasks the threshold-sampled and unrestricted reconstructions contain the same positives in every training and validation partition. For each split, the matched training partition keeps these positives and draws exactly as many negatives as the threshold-sampled training partition, uniformly without replacement from the negatives of the unrestricted training partition. The validation partition used for early stopping was built in the same way with a separate sampling seed. Because the unrestricted negatives are a uniform sample of the candidate pool, so are the matched ones. Positive count, negative count and positive rate therefore equal those of the threshold-sampled set (39.9% and 25.0%, against 16.5% and 16.7% in the unrestricted reconstruction), while the negatives may come from any protein carrying a site of the task. Architecture, initializations, loss weighting and the permutation seed are those of the main experiments. Three conditions (sequence-only, ESM-2 and permuted ESM-2), three splits and two initializations give 18 fits per task, and each ensemble was scored on both test constructions, which were not changed. The primary outcome is the ESM-2 ΔAUROC on the unrestricted test, with the three splits as replicates and the tasks reported separately; the threshold-sampled and unrestricted values are those of the main experiment. The rule fixed in advance reads a task as showing that class ratio and training-set size alone do not explain the contrast if the matched contribution is positive in all three splits and its mean is closer to the unrestricted than to the threshold-sampled mean.

### Independent mouse dataset

The mouse experiment followed a design fixed in writing before any site was mapped or any model trained. Sites come from the phosphosite table of a mass-spectrometry draft of the mouse proteome [17] (PRIDE PXD030983; Supplementary Table 2 of that study, 41 tissues of C57BL/6N mice). We kept sites with a localization probability of at least 0.75, an intensity in at least one tissue and a single leading protein, and whose 31-residue sequence window is centered on the reported residue. After removal of duplicates, 29,054 S/T sites remained. Positions from the original search were not reused. Each site was placed by matching its window, with padding at the termini read as sequence ends, exactly and uniquely to the canonical UniProtKB/Swiss-Prot mouse sequence (release 2026_03, 17,283 entries) of an accession in its protein group, preferring the leading accession. This placed 25,140 S/T sites (86.5%) on 7,069 proteins; the design required at least 80%. Annotation depth here denotes the total number of mapped S, T and Y sites of a protein, as for human phosphorylation; 490 mouse proteins have an annotation depth ≥ 10.

The constructions were built with the reconstruction code of the human tasks, unchanged except for its inputs. Positives are all mapped S/T sites. Candidate negatives are the unannotated S/T residues of donor proteins: proteins of depth at least ten for the threshold-sampled construction, and proteins carrying at least one S/T site for the unrestricted one. Negatives were drawn uniformly with a target of five per positive. The unrestricted construction reached it (125,700 negatives, positive rate 16.7%), while the threshold-sampled pool allowed 3.6 per positive (90,863 negatives, 21.7%). The ratio-matched training and validation sets were drawn from the unrestricted negatives by the rule of the human control. The 7,069 proteins were clustered with CD-HIT at 40% identity (5,820 clusters), and three splits were generated as for the human tasks, with test and validation targets of 10% of sites each. The three constructions share the assignment of proteins to partitions. Each test partition holds 683–742 proteins and about 15,100 sites of the unrestricted construction. The ESM-2 650M feature, architecture, loss weighting, early stopping, initializations and permutation seed are those of the human experiments. Three training constructions, three splits and three conditions (sequence-only, ESM-2 and permuted ESM-2) give 27 ensembles, or 54 fits, and each ensemble was scored on both test constructions. No threshold, ratio, filter, reference or training setting was changed after a model result.

The primary statistic is the ESM-2 ΔAUROC averaged over splits, with the joint protein bootstrap described under Evaluation and statistics. Before any site was mapped, we fixed four possible outcomes, each with the conclusion it would support, checked in order so that the first that applies is reported: (A) TT above zero and TU below zero; (B) TU below zero and UU above zero; (C) TU below zero only; (D) TU not below zero. Above and below mean that the 95% interval excludes zero on that side. The ratio-matched contribution on the unrestricted test was read with the rule of the human control. Supplementary Note 9 lists the outcomes as rows A–D, each with its fixed label, and reports the observed row and a correction to the wording of its label made after the results were known. The four cells these rules read are shown in Table 1b, and all six cells in Supplementary Table 17.

### Diagnostics of annotation depth

For the depth probe, the target is log(1 + depth). Proteins covered by both the interaction and the ESM-2 tables are used, with the same five shuffled outer folds (seed 0) for both families; sample sizes are 12,365 (phosphorylation), 5,211 (methylation), 6,249 (acetylation), 10,761 (ubiquitination), 5,902 (sumoylation) and 2,701 (N-glycosylation). Features are standardized with outer-training-fold statistics. RidgeCV selects among 13 penalties spaced logarithmically from 10⁻² to 10⁴ by leave-one-out on the outer training data. We report the mean of the five held-out R² values. For the size adjustment, a linear model of log(1 + depth) on log(1 + candidate count) is fitted within each outer training fold. A separate ridge model then predicts the training residuals from the protein vector, and residual R² is evaluated on the held-out residuals. Candidate count alone gives R² = 0.056–0.240, and full sequence length 0.022–0.223. Residual R² has a different target and denominator from raw R², and the two are not additive.

For the score–depth analysis, we used threshold-trained ensembles evaluated on the unrestricted test. Within each task and split, site scores are averaged within proteins and correlated with depth by Spearman’s ρ; correlations are then averaged over splits. The label-rate comparison uses each protein’s positive fraction among its retained unrestricted sites.

For the neighborhood analysis, training proteins are restricted to those represented in both constructions and covered by the feature table. Each feature-covered test protein is assigned its 25 Euclidean nearest training proteins in the unstandardized feature space, and these identities are held fixed. For each label source, the positive fraction of each neighbor is computed from its retained sites and averaged over the 25 neighbors with equal weight, then correlated with the test protein’s mean score. Correlations are computed within splits and averaged.

For depth stratification, the union of test proteins across splits defines up to five quantile bins of depth, dropping duplicate boundaries caused by ties; candidate-count bins are defined in the same way. Within each task, split and model, scores on all unrestricted test sites are converted to percentile ranks, and the sequence-only rank is subtracted from the augmented rank site by site. Changes are averaged within bins, and splits are weighted equally (Supplementary Note 2).

### Within-protein variance

Over test proteins carrying at least five sites, we compute the within-protein mean square of predicted scores, MSW, for the sequence-only and the augmented model. Their ratio, MSW(sequence-only) / MSW(augmented), is formed from the means over splits. It equals 1.0 when the feature leaves within-protein variation unchanged, and it requires no labels. A ratio above 1 means that the feature compresses scores within proteins; a ratio near 1 does not exclude protein-level use, because a shift shared by all sites of a protein leaves the within-protein mean-square unchanged. Nor does a ratio above 1 identify protein-level use: multiplying every score of the augmented model by 0.5 gives a ratio of 4 without changing any ranking. We therefore report the ratio descriptively and do not use it as a diagnostic. The intraclass correlation ICC(1,1), with the Shrout–Fleiss correction for unequal group sizes, is reported alongside (Supplementary Fig. 4 and Supplementary Note 8).

### Sensitivity to missing positives

Let f(d) be the observed positive rate among candidate sites in a stratum of annotation depth d, and f_ref_ its largest value across strata. The true rate is modeled as g(d) = f_ref_ × (f(d) / f_ref_)^α, so α = 1 leaves the labels unchanged and α = 0 makes the true rate constant at f_ref_. A site observed as negative is relabeled positive with its posterior probability under this model; observed positives are never relabeled. For each α we draw 200 label sets, recompute both metrics for the fixed sequence-only and augmented predictions, and average over splits. Means over tasks count the two methylation tasks once, because one contains the other. We also solve for α within each task and split to reach a target inflation of the positive count. Details and limitations are in Supplementary Note 6.

A second check was specified before the databases were downloaded. Unrestricted test negatives recorded as sites of the task’s modification type in UniProtKB/Swiss-Prot (release 2026_03, experimental evidence only), CPLM or the PhosphoSitePlus phosphorylation dataset were matched by accession, position and residue, then relabeled as positives or dropped, and the fixed predictions were rescored. The harm was to be called robust if, after relabeling, the mean ESM-2 ΔAUROC over eight tasks stayed below zero, the mean with the two methylation tasks counted once retained at least half its value, and at least six of eight task means stayed negative (Supplementary Note 6).

### Synthetic populations

Each of 6,000 entities was assigned a latent propensity z ∼ N(0, 1) and a number of candidate items drawn from a heavy-tailed distribution. Item labels were drawn as Bernoulli(σ(w·x + logit p)), where x is a 16-dimensional item covariate, w a fixed random weight vector and p = σ(−1.6 + 1.15z) the entity’s propensity. The entity-constant feature is 16-dimensional, with one informative direction carrying z plus isotropic noise. Fidelity is the cross-validated ridge R² from this feature to log depth, measured as for the real features. Negatives were drawn with a target of five per positive, either uniformly or only from entities carrying at least T positives. The available pool capped the achieved ratio, so the positive rate of the training data rose from about 25% without a threshold to about 56% at T = 10. A fifth of the entities were held out, and their items were assembled twice, once under each rule. Models are two-layer perceptrons (64 and 32 units) in scikit-learn [44] with early stopping and an unweighted loss, fitted on the covariate alone, on the covariate plus the entity feature, and on the covariate plus a permuted feature. The comparison at T = 0 and T = 10 averages five replicate populations; the 36-cell scan over threshold and fidelity averages three.

The synthetic ratio-matched control was specified before it was run. It uses T = 10 and the highest fidelity of the scan (fidelity target 0.60) in five populations (seeds 0–4), of which the first three are populations of the scan. Within a population, three training sets share the entities, the split and both test sets: threshold-sampled, unrestricted, and matched. The matched set keeps every training positive and draws exactly as many negatives as the threshold-sampled set, uniformly without replacement from all unlabeled items of the training entities, so its positive count, negative count and positive rate equal those of the threshold-sampled set. Each set was fitted on the covariate alone, with the entity feature and with a permuted feature (45 fits). The permutation and the network initialization are shared across the three sets within a population, and every model is scored on both test sets. The primary outcome is the change in AUROC on the test drawn without a threshold. Populations, not items or entities, are the units of replication; the threshold-sampled and unrestricted fits of the first three populations reproduce the scan exactly.

### Evaluation and statistics

AUROC and AUPRC were computed with scikit-learn [44]. Under the natural class ratios of the reconstructions, AUPRC is the more informative of the two within a test set, and we treat it as primary there; Table 1 reports both for every cell. The two test constructions differ in class ratio, which sets the AUPRC of a random classifier, so absolute AUPRC values and the sizes of AUPRC differences are not comparable across them. Comparisons across test constructions, including the change in sign of a feature’s contribution between TT and TU, are therefore shown with ΔAUROC, which does not depend directly on the class ratio, and ΔAUPRC is reported alongside. AUROC also allows comparison with the published protocol, whose class-balanced test partitions make its AUPRC values incomparable to ours. For the two ratio-matched controls, the primary outcome fixed in advance was ΔAUROC on the test drawn without a threshold; ΔAUPRC was a secondary outcome (Supplementary Table 14 and Supplementary Note 4). Intervals for each cell come from a paired cluster bootstrap over whole test proteins (2,000 resamples) and are computed for the reported statistic, the mean over splits of the per-split ΔAUROC. Each resample draws proteins with replacement from the union of the three test partitions, and a protein in the test partition of more than one split carries the same multiplicity in each. Within each split the sequence-only and augmented models are scored on the same resampled sites, so the interval is on their difference, and the per-split differences are then averaged (Supplementary Note 8 and Supplementary Table 16). These intervals quantify test-protein sampling uncertainty conditional on the fitted models; they do not include uncertainty from retraining or redrawing the negative samples. We place no interval on means over tasks, because eight modification types are not drawn from a population. Across-task associations use Spearman’s ρ with an exact two-sided permutation p over all orderings of the tasks. These p values describe the ordering of the tasks examined, not inference to other modification types. N-glycosylation is excluded from across-task correlations because its sequence-only AUROC on the unrestricted test is 0.96, and a sequon rule alone reaches 0.94 (Supplementary Note 3); values including it are reported alongside.

## Data availability

Reconstructed datasets, partition assignments, per-site predictions for every cell of the cross-evaluation, trained model weights and all three feature matrices are deposited at https://doi.org/10.5281/zenodo.24184141. The same record holds the predictions, model weights and job logs of the ratio-matched controls, whose training sets are rebuilt from the deposited datasets by a script in the code archive, and the constructions, ESM-2 features, predictions, model weights and job logs of the independent mouse dataset. The per-task release was obtained from the DeepMVP portal (https://deepmvp.ptmax.org) no later than 13 March 2026, the timestamp of the directory into which it was downloaded; the exact date was not recorded. all_data.tar.gz was downloaded from the same portal on 28 July 2026. Checksums for every file are deposited with the code and with the archived data. The interaction embeddings used here, together with the STRING-to-UniProt mapping table from which they were derived, are archived in the same record; because node2vec is stochastic, rerunning the training script will produce a functionally equivalent but not bitwise-identical embedding, so the archived matrix should be treated as the canonical artifact. The mouse phosphosites were taken from Supplementary Table 2 of the mouse proteome draft [17], whose data are deposited in PRIDE under accession PXD030983, and mapped to UniProtKB/Swiss-Prot mouse canonical sequences, release 2026_03.

## Code availability

The analysis code is available at https://github.com/JustinLi2002/ptm-audit and archived at https://doi.org/10.5281/zenodo.21993819, a concept identifier that resolves to the most recent version. Version v1.6, used for this manuscript, is archived at https://doi.org/10.5281/zenodo.24184305; it adds the corrected cross-evaluation intervals, the ratio-matched controls, the external-annotation check, the independent mouse dataset and the scripts behind the figures to the earlier versions.

## Acknowledgments

We thank Chenwei Wang and Bo Wen for clarifying the provenance of the released datasets.

## Author contributions

J.L. designed the study, built the reconstructions, ran the experiments, and wrote the manuscript. J.Y. supervised the work and revised the manuscript.

