## Supplementary Information for "Do protein-level feature inputs improve post-translational modification prediction?"


Justin Li[1], Ji Yu[2]

[1] *Biomedical Informatics & Genomics, Tulane University School of Medicine, New Orleans, LA, USA*

[2] *Genetics and Genome Sciences, University of Connecticut Health Center, Farmington, CT, USA*


Numbered references in square brackets refer to the reference list of the main text.

#### Supplementary Notes

##### Supplementary Note 1. Protein identity under the published site-level split

This note gathers the analyses of the earlier release under its published site-level split, together with the definitions they use. Under that split, protein identity alone determines most labels, which motivates the protein-disjoint design of the main text. Supporting data are in Supplementary Figs 6 and 7 and Supplementary Tables 9–13.

###### *Label homogeneity, the identity baseline and the recovery ratio*

Let $S_p(D)$ denote the candidate sites on protein p in partition D, and $y_i$ the label of site i. A protein is label-homogeneous in D when all of its sites there carry one label:

$$| \{ y_i : i \in S_p(D) \} | = 1$$

Two quantities must be distinguished. A protein is label-homogeneous when all of its sites in a partition carry one label; it is *pure-positive* when that label is positive. Under the donor threshold the two coincide for proteins below it, and in six of eight tasks the two statistics are identical, differing by 2.5 points in a seventh. They diverge in phosphorylation Y, where 40.8% of training sites lie on homogeneous proteins but only 2.4% on pure-positive ones, because that task alone has a substantial population of proteins that are homogeneous by chance — all-negative — rather than by construction. We report both, and use the pure-positive share wherever the quantity of interest is what the donor threshold controls.

For each task we report the proportion of training proteins satisfying this and the proportion of training sites residing on them. For the test partition we report the proportion of sites whose protein is homogeneous in training, and the accuracy of assigning each such site its protein’s training label.

The identity baseline scores every test site by the positive rate of its protein in the training partition,

$$s(i) = | \{ j \in S_{p(i)}(train) : y_j = 1 \} | / | S_{p(i)}(train) |$$

with 0.5 assigned to proteins absent from training. It uses no sequence information and is the Bayes-optimal protein-constant scorer under empirical training rates. It is not a strict upper bound on what a protein-constant feature can encode: a feature that smooths across similar proteins could estimate a protein’s rate better than its own empirical rate does.

The permutation control is described in Methods. Writing A for the ensemble AUROC of a condition, we summarise its outcome as the proportion of the real feature’s gain that the permutation recovers,

$$R = (A_{perm} - A_0) / (A_{real} - A_0)$$

where $A_0$ is the sequence-only baseline. We report the two absolute differences $A_{real} - A_0$ and $A_{perm} - A_0$ as the primary quantities, because R is unstable when the real feature gives little gain; R is a summary.

R near 1 shows that the measured gain can be reproduced without preserving the correspondence between proteins and their own vectors. It does not show that the real and permuted models use the same information, or that the model with the real feature uses none of its biological content. A negative R shows only that the real and permuted features move AUROC in opposite directions relative to the baseline; it does not show whether the model uses the feature to identify proteins. Nor does it establish content use, because a feature carrying no information at all also falls below baseline by adding parameters the model must learn to discount. The evidence for transferable content is the paired comparison $A_{real} > A_{perm}$, and, as the main text shows, that comparison is itself conditional on how the test partition was constructed. We therefore report $A_{real} - A_0$, $A_{perm} - A_0$ and $A_{real} - A_{perm}$ for every condition and both test constructions, with R as a summary only. R is undefined when the real feature gives no gain, and is reported only where $A_{real} \neq A_0$. Applied to the published construction the control was run on the 605-dimensional kinase–substrate feature for the six non-phosphorylation tasks, the two phosphorylation tasks being excluded because those scores are themselves phosphorylation site predictions and would enter as a second predictor of the target rather than as a protein-level prior; applied to our protein-disjoint reconstructions it was run on the 128-dimensional node2vec interaction embedding and on the 1280-dimensional ESM-2 and 1024-dimensional ProtT5 embeddings for all eight.

##### *What the benchmark measures and what it is taken to establish*

The failure examined in the main text is not that a model uses information about the protein a site belongs to. It is a mismatch between the quantity a benchmark measures and the claim the measurement is taken to support.

Under a site-level split, sites from the same protein appear in both the training and the test partition. A predictor can then score well by recognising which protein a site belongs to and reporting that protein’s training label, without resolving which residues within it are modified. The accompanying claim, however, concerns two things the benchmark does not measure: the prediction of individual sites, and generalisation to proteins the model has not seen. The identity baseline defined above measures the first gap directly; it reads amino acids not at all and reaches AUROC between 0.77 and 0.96 across the eight tasks (Supplementary Table 9).

Protein identity is therefore not intrinsically leakage. It becomes leakage under two conditions together: the evaluation must let identity determine the label, and the reported claim must not acknowledge that it does. Removing either condition removes the problem — either by partitioning so that identity carries no information, or by stating the claim as one about protein-level ranking rather than site-level prediction.

The two conditions are not independent here, which is why correcting the split alone is insufficient. Establishing that a protein-level feature generalises requires a test set of proteins the model has not seen that carry both labels. In the published data no such set exists: every protein absent from its training partition is label-homogeneous by construction, because the donor threshold admits negatives only from proteins already carrying positives.

##### ***The identity baseline and the permutation control on the earlier release***

Under the published site-level split, 7.5–33.3% of test sites lie on proteins that are label-homogeneous in training. Assigning each such site its protein’s training label is correct, in the published release, for 100.0% of them in five of eight tasks and 99.6–99.8% in two more. The exception is phosphorylation Y (80.2%), the only task in which a substantial share of homogeneous proteins are homogeneous by chance — all-negative — rather than by construction. The identity baseline reaches AUROC 0.77–0.96 and exceeds the sequence model on both methylation tasks (0.9571 against 0.9503 for K/R; 0.9450 against 0.9306 for R; Supplementary Fig. 6 and Supplementary Table 9).

Removing sites on proteins that are label-homogeneous in training, together with sites on proteins absent from training — which are homogeneous by construction for the same reason — tests how much of the identity baseline’s performance depends on these proteins. The identity baseline falls by 0.043 to 0.333 (mean 0.132) while the sequence model changes by −0.001 to +0.065 (mean change +0.016), an eightfold difference. A cluster bootstrap resampling whole proteins gives a 95% interval for the difference of the two declines that excludes zero in all eight tasks (Supplementary Table 11), including phosphorylation Y (+0.048, 95% CI +0.023 to +0.074), which an earlier site-level analysis had reported as the exception. The sequence model does decline significantly in five tasks, so the restricted subset is not uniformly easier, but the effect is an order of magnitude smaller; in phosphorylation S/T it improves slightly on the restricted subset (−0.0013, 95% CI −0.0021 to −0.0006). The restricted subset retains 59.2% to 92.0% of test sites.

Selecting proteins by label homogeneity may also change the distribution of other protein-level properties, so this comparison does not isolate homogeneity from those differences. N-glycosylation is the clearest case: the sequence model moves by +0.0036 (95% CI +0.0013 to +0.0065) while the identity baseline falls by 0.3333 (95% CI 0.2907 to 0.3825), consistent with N-glycosylation being governed by a local sequon rather than protein-level context (Supplementary Note 3). The magnitude of the artefact tracks the pure-positive share of training sites across tasks (Supplementary Table 1; Spearman $\rho = 0.95$, $n = 8$; $\rho = 0.96$ when the two nested methylation tasks are collapsed into a single unit by averaging).

If protein-level features encode biological context, permuting the mapping between proteins and vectors should remove their contribution. Permuting the 605-dimensional kinase–substrate vectors across proteins recovers 96.2–102.3% of the gain obtained with the real vectors (mean 99.4%; Supplementary Fig. 7 and Supplementary Table 12). No task retains a detectable advantage for the genuine features. Because the permutation is confined to proteins that carry a vector, the zero-vector indicator for uncovered proteins is identical in both conditions. What the permutation shows is therefore that the measured gain can be reproduced without preserving the correspondence between proteins and their own vectors: a protein-constant feature with enough capacity to distinguish proteins recovers essentially all of the gain attributed to the kinase–substrate prior. It does not show that the two models use the same information, or that the model with the real vectors uses none of their biological content. This is a statement about the feature under this benchmark, this architecture and this training protocol, not a claim that an arbitrary constant vector would behave identically — a low-dimensional or heavily colliding feature might not.

##### ***Donor restriction amplifies protein lookup under site-level splitting***

Homogeneity creates the vulnerability; the partitioning scheme determines whether it is exposed. Crossing the two factors on our reconstructions (Supplementary Table 13), a site-level split over threshold-sampled data leaves, averaged over tasks, 19.6% of test sites determinable by protein lookup at 99.2% accuracy, whereas the same split over unrestricted-sampled data leaves 5.0% determinable at 62.8% accuracy — far below the 99.2% obtained under threshold sampling, and consistent with incidental rather than constructive homogeneity. Under a protein-disjoint split no test site is determinable under either sampling rule. Removing the donor threshold reduces this lookup opportunity; protein-disjoint splitting eliminates direct lookup from a test protein’s own training labels.

The published data does not permit the most direct diagnostic — evaluating on proteins absent from training — because every such protein is homogeneous by construction. Proteins appearing only in the test partition carry a median of one annotated site, and 100% of their sites are positive in all eight tasks, leaving the subset single-class and its AUROC undefined.

##### Supplementary Note 2. Depth stratification using full-sequence candidate counts

Annotation depth and candidate count are related but distinct. Depth counts annotated positions; candidate count records how many residues of the target type occur in the full sequence. Counting retained rows instead would make the size variable depend on the negative-sampling construction. Supplementary Fig. 1 therefore crosses merged annotation-depth bins with full-sequence candidate-count bins. Within each split we rank all unrestricted test sites before dividing them into bins. The plotted value is the bin's mean percentile change after adding ESM-2, averaged equally across the three splits.

The shallow-minus-deep contrast is positive within all five candidate-count strata in all eight tasks under threshold-sampled training, ranging from 1.4 to 38.9 percentile points across the 40 comparisons. Protein size also remains associated with the ranking change. Conditioning on coarse size bins does not remove all variation in length, composition or annotation coverage, and these descriptive contrasts do not prove that depth alone causes the change. We use full-task percentile ranks to measure movement between groups; a metric calculated separately inside each bin would answer a different question about discrimination within that group.

Depth ties yield five bins for phosphorylation S/T, phosphorylation Y and ubiquitination; four for acetylation, methylation R and sumoylation; and three for methylation K/R and N-glycosylation. The accompanying tables report counts for every split and flag cells with fewer than 200 sites. Across complete depth bins, the threshold-trained shallow-minus-deep contrast is positive in all eight tasks for all three features: 6.2–25.2 percentile points for interaction embeddings, 11.6–30.8 for ESM-2 and 12.7–34.6 for ProtT5. With unrestricted training the contrast reverses in seven tasks for interaction embeddings and in four for each language model. Phosphorylation Y retains a positive contrast for every feature (2.8, 9.2 and 8.9 points, respectively). The depth contrast and the feature's overall $\Delta$AUROC need not share a sign: depth is one grouping variable, not a complete account of site discrimination.

##### Supplementary Note 3. A second construction asymmetry inflates the N-glycosylation benchmark

An unrelated asymmetry affects the N-glycosylation task. Positives were filtered to the canonical sequon N-X-S/T with $X \neq P$; negatives were not. In the published test set every positive is a sequon while only 5.8% of negatives are, so a classifier consisting solely of the sequon indicator attains AUROC 0.9708 against 0.98 reported for the deep model. The gap persists after correction: on the unrestricted test of the protein-disjoint reconstruction, the sequon rule alone reaches AUROC 0.9428 against 0.9615 for the full sequence model trained on threshold-sampled data. We flag this as a caveat for interpretation: performance on this task is largely determined by a local motif, which limits its resolution for evaluating protein-level contributions.

#### Supplementary Note 4. The threshold-by-fidelity scan and the ratio-matched control

Two features of the scan in Fig. 4a bear on how the real result should be read, and neither is visible from the point measurements. A third paragraph gives details of the ratio-matched control in Fig. 4c.

First, harm is already present at $T = 20$ when the feature is nearly uninformative (−0.124 at $R^2 = 0.006$) and grows with fidelity, to −0.289 at $R^2 = 0.305$. A permuted copy of the feature, which keeps its constancy within entities but carries no information about them, costs −0.096 to −0.126 at $T = 20$ at every fidelity. The harm near zero fidelity is therefore what any entity-constant vector costs under this rule, and the further harm as fidelity rises comes from the information the feature carries. The scan does not divide the first part further: the threshold changes which entities supply negatives, the class ratio and the training-set size together. The real data allow the same comparison through the permutation control: on the unrestricted test after threshold-sampled training, ESM-2 changes AUROC by −0.101 and its permuted copy by −0.074 (eight-task means).

Second, the highest fidelity reached in the synthetic scan is $R^2 = 0.305$, within the lower part of the 0.263–0.577 range obtained for ESM-2 in the real-data depth probes. This is a descriptive comparison. The populations, feature dimensions and outcome-generating processes differ, so a larger real-data $R^2$ does not imply that the synthetic scan bounds or understates real-data harm. The fidelity axis is estimated from held-out prediction of depth in the generated population rather than equated with the generative noise parameter.

Third, the ratio-matched control in Fig. 4c. Its design ($T = 10$, fidelity target 0.60, populations 0–4, outcomes and decision rule) was recorded before it was run, and the threshold-sampled and unrestricted fits of populations 0–2 reproduce the corresponding cells of the scan exactly. The matched and threshold-sampled training sets contain the same positives and on average 25,811 negatives (positive rate 56.1%), against 96,844 negatives for the unrestricted set (25.4%). Because the matched set draws fewer negatives than the unrestricted set from the same entities, some entities receive none by chance: 1.7% of its training items lie on pure-positive entities, against 24.9% for the threshold-sampled and 0.01% for the unrestricted set. On the unrestricted test, ΔAUPRC averaged −0.146, +0.087 and +0.090 after threshold-sampled, matched and unrestricted training, and the permuted feature changed AUROC by −0.048, −0.009 and −0.018. On the threshold-drawn test the real feature lowered AUROC after all three (by 0.049, 0.044 and 0.045). Relative to the unrestricted set, matching changes the class ratio, the training-set size and the coverage of negatives together, so the near-equality of matched and unrestricted training (paired differences −0.001 to +0.003) does not apportion the effect among them. The directly controlled comparison is between threshold-sampled and matched training, which have the same positives and the same number of negatives and differ in which entities supply the negatives. The same control on two real tasks is shown in Fig. 2g,h and Supplementary Table 14.

##### Supplementary Note 5. Per-task detail for the authors’ current release

The three smallest interaction-feature effects on the current release (−0.0028, −0.0029 and +0.0040 AUROC) should not be counted as directional: the run-to-run spread across validation seeds is estimated on one degree of freedom and cannot resolve effects of this size, and two of the three reverse sign between AUROC and AUPRC — phosphorylation Y (+0.0040 AUROC, −0.0095 AUPRC) and N-glycosylation (−0.0029 AUROC, +0.0012 AUPRC). AUPRC otherwise gives the same ordering as AUROC, with a mean of −0.038 for the real feature against −0.084 for its permutation, and agrees on the sign of every real-versus-permuted comparison.

Magnitudes diverge more than signs. The widest gap is methylation K, at −0.0596 AUROC against −0.0137 AUPRC; it is the task with the lowest baseline AUPRC, at 0.32, where AUPRC responds differently to a change in ranking than AUROC does.

Run-to-run dispersion also rises. The across-validation-seed sample standard deviation of AUROC is larger with the feature than without it in seven of eight tasks (median 0.0038 against 0.0003), and larger again under permutation (median 0.0134). With two validation seeds these are one-degree-of-freedom estimates, so we neither test them nor interpret their direction: we know of no established expectation for how a feature carrying genuine interaction signal should change run-to-run dispersion.

Over all eight tasks the rank correlation between the harm and label homogeneity is $\rho = -0.45$, which $n = 8$ is too small to resolve. Excluding N-glycosylation, whose sequence-only baseline on that release is 0.985 and leaves little variance for a protein-level feature to affect, gives $\rho = -0.71$ over seven tasks (exact $p = 0.09$).

##### Supplementary Note 6. Sensitivity of the unrestricted-test result to missing annotation

Let $f(d)$ be the observed positive rate among candidate sites in a stratum of merged-type annotation depth $d$, counting each annotated position once, and let $fref$ be its largest value across strata. We write the true rate as $g(d) = fref \times (f(d) / fref)\alpha$ and the probability that a true site was annotated as $\pi(d) = f(d) / g(d) = (f(d) / fref)1-\alpha$. At $\alpha = 1$ the true rate equals the observed rate, $\pi \equiv 1$, and no sites are imputed; this reproduces the analysis in the main text and serves as the procedure’s internal check. At $\alpha = 0$ the true rate is constant at $fref$ across all strata: the entire observed relationship between depth and modification rate is attributed to study bias, and shallowly annotated proteins are taken to be as heavily modified as deeply annotated ones. The posterior that a site observed as negative is in fact positive is $q(d) = g(1 - \pi) / [g(1 - \pi) + (1 - g)]$. Observed positives are never re-labelled; the curated sets are treated as free of false positives. For each $\alpha$ we draw 200 label sets, recompute AUROC and AUPRC for the sequence-only and augmented models, and average the difference over three protein-disjoint splits.

Two choices matter. First, the reference stratum is the one with the highest observed rate, not the deepest. The observed rate per candidate site is not monotone in merged annotation depth: in phosphorylation Y it rises from 0.088 in the shallowest stratum to 0.133 at depths of 16–25 and then falls to 0.123 in the deepest, because the candidate count grows with protein length faster than the annotated site count does in heavily studied proteins (median candidates per stratum 11, 13, 17, 14, 22, 25). Anchoring on the deepest stratum would require clipping ratios above one, which sets $q$ to zero in exactly the strata that clip. Anchoring on the maximum requires no monotonicity and is the most adversarial choice available in this family: every other anchor implies a smaller false-negative burden. Second, the denominator of $f$ is the candidate count, not the retained negative count. Negatives in the unrestricted reconstruction are a uniform, label-blind subsample of candidates, so $q$ applies to them unchanged; but computing $f$ from the retained rows alone would overstate the observed rate and understate the imputed burden, biasing the analysis towards the conclusion it is meant to test.

Under ESM-2, mean ΔAUROC over eight tasks moves from −0.1008 at $\alpha = 1$ to −0.0540 at $\alpha = 0$, and the number of negative task means falls from seven to five. Under the interaction embedding it moves from −0.1250 to −0.0770, and from eight negative tasks to six. After collapsing the nested methylation tasks into one unit, the corresponding means are −0.0814 to −0.0351 and −0.1043 to −0.0568, retaining 43% and 54% of the original mean harm. The five-point $\alpha$ grid changes gradually; it does not establish behaviour at every intermediate value.

We also solve for $\alpha$ separately within each task and split to target a specified inflation $\lambda$ of the positive count. For example, $\lambda = 1.10$ means 10% more true positives than observed positives, rather than 10% of true positives missing. The mean per-task ceiling ranges from 1.14-fold to 2.04-fold. A target of 1.10 is reached in every split: mean ΔAUROC over seven units is −0.0692 for ESM-2 and −0.0919 for the interaction embedding, retaining 85% and 88%, with seven of eight task means negative for both. At $\lambda = 1.25$ the means are −0.0559 and −0.0786, retaining 69% and 75%. Some splits in four tasks cannot reach this target and are evaluated at $\alpha = 0$ instead. Supplementary Table 7 marks a task whenever at least one of its splits is capped; consequently a marked task mean need not equal that task's mean at $\alpha = 0$.

Three limitations apply. Merged-type depth is used throughout, so that $d$ matches its definition in Fig. 3, but for phosphorylation Y this counts serine and threonine sites as evidence that tyrosine sites were assayed, which is only a proxy. The number of depth strata is set by the distinct depth values available and ranges from three (N-glycosylation, two splits) to six; coarser stratification gives a lower-resolution estimate of $q$. The intervals accompanying these values in the archived output are Monte Carlo intervals over label draws for a fixed test set; they describe the variability introduced by imputation and are not confidence intervals for the effect. A direct test would restrict the evaluation to sites on peptides with documented mass-spectrometric coverage, where non-observation carries information rather than merely reflecting that the protein was never assayed. We did not attempt it because it requires per-peptide detection evidence matched to the residue positions of this benchmark, which the repositories expose per experiment rather than per site, and assembling that mapping across the eight modification types is a project in itself. We regard it as the most direct test available of the unrestricted-test result and state the specification here so that it can be run: for each candidate residue, require that at least one peptide covering it was observed in a dataset that assayed the modification in question, and evaluate only on those residues.

##### *Sites recorded in external databases*

The test proposed above needs per-peptide detection evidence. A weaker check that can be run asks how many unrestricted test negatives are already recorded as sites outside the benchmark. Its sources, matching rules, analyses and decision rule were written down before any database file was downloaded. Three sources were used, restricted to human proteins: UniProtKB/Swiss-Prot release 2026_03, reviewed entries of reference proteome UP000005640 with experimental evidence (ECO:0000269 or ECO:0007744) [34]; CPLM [37], the successor of PLMD, for acetylation, methylation, ubiquitination and sumoylation of lysine; and the phosphorylation dataset of PhosphoSitePlus [35], in a copy downloaded in June 2025. The other PhosphoSitePlus datasets were not available for download at the time of the analysis. Each task was matched to its modification types: methylation K/R to methylated lysine and arginine, methylation R to methylated arginine, and N-glycosylation to N-linked glycosylation, which only UniProt records. A database site was matched to a candidate when accession and position agreed and the residue at that position of our reference sequence was the task residue; 0.2–1.3% of the sites of each source failed this check and were dropped.

The deposited per-site predictions of the threshold-trained ensembles were rescored without retraining. Unrestricted test negatives recorded in any source were either relabelled as positives, the pre-specified primary correction, which treats every database site as a true site, or dropped from the test. The harm was to be called robust if, after relabelling, the mean ESM-2 $\Delta$AUROC over eight tasks stayed below zero, the mean with the nested methylation tasks collapsed into one unit retained at least half of its value, and at least six of eight task means stayed below zero.

Summed over tasks and the three splits, 36,828 unrestricted test-negative observations are recorded in at least one source; because test partitions of different splits overlap, they are 33,963 distinct task–protein–position combinations. The recorded share ranges from 0.09% of the test negatives in methylation R to 14.8% in phosphorylation Y (Supplementary Table 15). Relabelling them moves the mean ESM-2 $\Delta$AUROC over eight tasks from −0.1008 to −0.0986, and over seven units from −0.0814 to −0.0791, retaining 97.2%; seven of eight task means stay below zero, so the criterion is met. Dropping them instead gives −0.1019. The interaction and ProtT5 features retain 96.3% and 97.1% after relabelling, and each source alone retains at least 97.7% for ESM-2. In phosphorylation S/T, adding PhosphoSitePlus raises the recorded share of unrestricted test negatives from 0.25% with UniProt alone to 6.3%, yet $\Delta$AUROC moves only from −0.0266 to −0.0247. The gains in TT and UU are also little changed: after relabelling, +0.0437 becomes +0.0389 in TT and +0.0376 becomes +0.0377 in UU.

Recorded sites are not spread evenly over proteins. In seven of eight tasks the threshold-sampled test negatives are recorded more often than the unrestricted ones, for example 15.4% against 8.2% in acetylation K; the exception is phosphorylation Y (13.6% against 14.8%). Within the unrestricted test, negatives on donor proteins are recorded 1.4 to 4.3 times as often as those on other proteins in seven tasks, and 0.54% against 0.05% in methylation R. As far as these databases can measure it, the label noise left by not excluding database sites from the negative pool (Methods) is therefore larger in the threshold-sampled construction. Among unrestricted test negatives, ESM-2 places the recorded ones lower relative to the other negatives than the sequence-only model does in six of eight tasks; in acetylation K, for example, the AUROC separating recorded from other negatives falls from 0.668 to 0.534. The exceptions are phosphorylation Y (+0.016), the one task in which ESM-2 does not lower AUROC in TU, and ubiquitination K (+0.007). Positives that the databases already record therefore cannot explain most of the harm. The rescoring does not exclude positives that no database records, and it does not test how label noise among the training negatives affects the models.

This check is weakest where the concern is largest. The databases are themselves most complete for well-studied proteins, so they reveal missing positives only where someone has looked; on the shallowly annotated proteins where the model above places most of its missing positives, they say little. Relabelling also treats every database site as true, including sites from high-throughput mass spectrometry; with PhosphoSitePlus restricted to sites with low-throughput evidence, the share retained when that source is used alone is 99.4% instead of 99.5%. Methylation R and N-glycosylation rely on UniProt alone.

##### Supplementary Note 7. Homology proximity is unlikely to explain the language-model result

Because the protein-disjoint splits are defined by sequence identity at 40% and language models capture remoter homology, the language-model result invites the objection that it reflects homology leakage across the partition boundary.

Two observations make it unlikely to be the main explanation. First, the ratio of the median cosine distance from a test protein to its nearest training protein, over the corresponding leave-one-out distance within the training set, is 1.33 for the language-model features against 1.10 for the interaction features: relative to its own scale, the partition separates test from training more cleanly in language-model space, not less. Second, the increase in the correlation between a protein’s prediction error and its distance to the nearest training protein — the signature homology transfer would leave — is largest in the tasks where the feature does *least* harm and smallest where it does most (rank correlation +0.86, $n = 8$). The three tasks with the largest harm (methylation K and R, acetylation K; $\Delta$AUROC −0.178 to −0.249) show increases of −0.07 to +0.20, while the two with the largest increases (phosphorylation Y and S/T, $\Delta$AUROC +0.015 and −0.027) show +0.45 and +0.50. Homology transfer that drove the harm would be expected to produce the opposite ordering. Neither observation excludes every form of homology transfer: distances to the nearest training protein and a rank correlation over eight tasks cannot detect transfer through relationships that these distances do not capture.

The absolute distances are nonetheless small: the median cosine distance from a test protein to its nearest training protein is 0.017 in language-model space. The defence rests on the relative comparison and the rank ordering, not on absolute separation, and a structure-based partitioning would be a stronger control.

#### Supplementary Note 8. Estimator choices, feature tables and model details

This note collects the parts of the method that argue for a choice rather than describe one. They are set out here so that a reader who wants to check them can, without interrupting the pipeline in Methods.

##### *Estimators and design*

**Why the bootstrap resamples proteins.** Confidence intervals are percentile intervals from 2,000 resamples of whole proteins, taking all sites of each sampled protein. Site-level resampling assumes site independence, which the intraclass correlations reported in this work contradict directly: within-protein correlation of predictions rises from 0.05–0.15 to 0.23–0.87 once a protein-level feature is added.

**The interval is computed for the reported statistic.** The cross-evaluation point estimates are means over the three splits of the per-split difference, and each resample computes the same quantity. Proteins are drawn with replacement from the union of the three test partitions. A protein that lies in the test partition of more than one split enters each of them with the same multiplicity, so the dependence between splits is kept; such proteins number 75–323 of 808–3,593, depending on task and test construction. Within each split the two models are scored on the resampled sites, and the per-split differences are averaged (Supplementary Table 16). Pooling the resampled splits and scoring them once would estimate a different quantity, whose point estimate differs from the split mean by up to 0.034 AUROC: for ProtT5 in methylation K/R under TT, the pooled difference is +0.037 against a split mean of +0.072.

**Why the identity-baseline test is on the paired difference.** The test is on the difference of declines — the identity baseline’s minus the sequence model’s — rather than on whether two marginal intervals overlap. Non-overlap of marginal intervals is a conservative non-standard heuristic; the claim concerns the difference, and the difference can be resampled directly. Marginal intervals widen under protein-level resampling, as expected, but the interval on the difference narrows: restriction is itself a protein-level operation, so under protein resampling a protein enters the full and the restricted subset together and the two AUROCs move jointly, whereas site resampling decoupled them artificially.

**Intraclass correlation.** To ask whether a protein-level feature makes predictions depend on the protein rather than the site, we compute the one-way random-effects intraclass correlation of predicted scores across sites of the same protein, over test proteins carrying at least five sites. With a proteins, MSB and MSW the between- and within-protein mean squares, and $n_0$ the Shrout–Fleiss correction for unequal group sizes,

$$ICC(1,1) = (MSB - MSW) / (MSB + (n_0 - 1) \cdot MSW)$$

where $n_0 = (N - \Sigma k_i^2 / N) / (a - 1)$ for group sizes $k_i$ summing to N. A naive ratio of the observed between-protein variance to the total would overstate this quantity, because the observed variance of protein means also contains within-protein sampling noise; the value here is the variance-component estimate.

We also report the ratio of within-protein mean squares between the sequence-only and the augmented model, MSW(base) / MSW(+feature). That ratio equals 1.0 when within-protein variation is unchanged. A ratio above 1 shows that the feature compresses scores within proteins; a ratio near 1 does not show that the feature is used for site-level information, because a shift shared by all sites of a protein leaves within-protein variance unchanged. Nor does a ratio above 1 identify protein-level use: multiplying every score of the augmented model by 0.5 gives a ratio of 4 without changing any ranking, so the ratio is reported descriptively. Unlike the ICC, the ratio is not bounded above by the baseline grouping, which differs substantially across tasks. Both quantities are computed separately for each training construction and each feature family.

**Why both test constructions are evaluated.** Evaluating only on the unrestricted reconstruction, on the grounds that a threshold-sampled test partition is inflated, would leave the decisive comparison unmade: that reasoning applies to a site-level split and not to a protein-disjoint one.

**Ensemble sizes.** The two experimental protocols use different ensemble sizes for different reasons. The published-protocol experiments reuse the published ten-model outlier-excluded ensemble so that their absolute values remain comparable with the numbers already in print; the protein-disjoint experiments are our own construction, and there we traded ensemble size for splits, using two initialisations across three protein-disjoint splits rather than ten within one. The consequence is that the reported dispersion reflects split-to-split variance rather than a full accounting of training stochasticity; we report sign consistency across splits in preference to parametric tests, for which three splits are too few. The all_data experiments use two validation-split seeds rather than independent test partitions, because the test split there is fixed by the authors.

##### *Feature tables*

**node2vec parameter selection.** The return and in-out parameters $(p, q)$ were selected from {(1, 0.5), (1, 1), (4, 1), (4, 4)} by maximising the mean cosine similarity of connected node pairs, which chose (1, 0.5). The criterion uses no PTM labels and no downstream performance, so the embedding is not tuned on the task it is later evaluated against. Because that criterion would also reward a degenerate solution in which all vectors coincide, we checked the resulting embedding: the mean cosine similarity of randomly paired proteins is 0.186, so no collapse occurred.

**The STRING-to-UniProt mapping.** The mapping table has 18,423 rows, one per STRING node, and the feature matrix has the same number. Of these, 377 carry no UniProt accession, and 37 accessions are reached by more than one node — up to thirteen for histone H4 (P62805), whose gene copies each have a distinct STRING identifier and a distinct embedding — accounting for 66 redundant rows. When the matrix is indexed by accession at training time the last occurrence in table order is retained, so 17,980 of the 18,423 rows are reachable and any protein outside that set receives a zero vector. This affects every condition identically and so does not bear on the comparisons reported, but it is worth stating because the zero-vector indicator is itself constant within a protein.

**ProtT5 input conventions.** A second language-model feature uses frozen mean-pooled ProtT5-XL-U50 embeddings [16], 1024 dimensions, one vector per protein, over the same 16,336 proteins. ProtT5 uses relative position embeddings and has no fixed context limit, so the 1022-residue window and 256-residue overlap are not required by the model; they are imposed so that the two language-model features differ only in the encoder. Three input conventions differ from ESM-2 and fail silently if missed: residues must be space-separated, the rare codes U, Z, O and B must be mapped to X, and the tokenizer appends an end-of-sequence token without prepending a start token, so residue j occupies position j rather than j+1. Weights were used in half precision.

**Collapse checks for the language-model features.** The collapse check applied to the node2vec embedding does not transfer to this feature family. The raw mean pairwise cosine similarity is 0.869 for ESM-2 and 0.407 for ProtT5, which reflects the known anisotropy of transformer representations rather than degeneracy: after subtracting the mean vector both are near zero, 0.001 and 0.003. The effective rank of the centred features, defined as $(\Sigma_i \sigma_i)^2 / \Sigma_i \sigma_i^2$, is 200.5 of 1280 for ESM-2 against 346.2 of 1024 for ProtT5. Both exceed the 128 dimensions of the interaction feature. These figures describe how the vectors spread, not how much protein-level information a model can extract from them, so they do not settle whether representational capacity contributes to differences between features. Likewise, the two language models differ in overall geometry, but this does not show that their agreement arises from different mechanisms: both may encode the same protein-level property, such as annotation depth, in different coordinates. The features are used uncentred, so that the two features differ only in source.

#### Supplementary Note 9. Independent-source replication of the training-construction effect in mouse phosphorylation S/T

##### *Purpose*

The eight human tasks were rebuilt from one benchmark, so they are not independent tests of whether the donor threshold changes the measured contribution of a protein-level feature. We therefore applied the same negative-sampling intervention to phosphorylation data from an independent experimental source: the phosphosite table of a mass-spectrometry draft of the mouse proteome [17], which covers 41 tissues of C57BL/6N mice and is deposited in PRIDE as PXD030983. The source differs from the human annotations in species, laboratory, samples and processing; it shares the feature model (ESM-2) and our training code. The ten-site threshold is an intervention we imposed on these data. We do not suggest that the original study used such a rule or made any error. The question, data, filters, constructions, models, outcomes, decision rule and the labels of its rows were fixed in writing before any reference sequence was mapped, before any construction statistic beyond preliminary site counts was computed and before any model was trained.

##### *Sites and mapping*

Of the 121,521 rows of the phosphosite table (Supplementary Table 2 of the source, the sheet of 41 organs), 45,692 have a localization probability of at least 0.75 and an intensity in at least one tissue. Of these, 33,801 have a single leading protein and 33,779 a 31-residue window centred on the reported residue. Removing duplicates of accession, position and residue leaves 29,437 sites, 29,054 of them S or T. Positions from the original search, made against a 2018 UniProt proteome, were not reused. Each site was placed by matching its window, with padding read as a sequence end, exactly and uniquely to the canonical UniProtKB/Swiss-Prot mouse sequence (release 2026_03, 17,283 entries) of an accession listed in its protein group; the leading accession was tried first. 20,262 sites were placed on the leading accession and 5,227 on another accession of the group. Of the remainder, 3,208 had no Swiss-Prot entry among the accessions of their group, 718 matched no entry, and 22 matched more than one entry or more than one position. After 14 duplicates created by mapping were merged, 25,475 sites remain, 25,140 of them S/T, or 86.5% of the prefiltered S/T sites. The design fixed 80% as the share below which we would stop. The S/T sites lie on 7,069 proteins, of which 490 carry at least ten mapped S, T or Y sites, and 17,103 S/T sites (68.0%) lie on proteins below that depth.

##### *Constructions and splits*

The constructions were built by the reconstruction script of the human tasks, unchanged except for its inputs and with the human settings: all mapped S/T sites as positives, annotation depth on merged S/T/Y, a target of five negatives per positive, uniform sampling and seed 0. The unrestricted construction draws 125,700 negatives from 673,185 candidates on 7,069 proteins and reaches the target. The threshold-sampled pool on the donor proteins holds 90,863 candidates, all of which are drawn (3.6 per positive). Over the whole construction, pure-positive proteins hold 14.7% of threshold-sampled sites and 0.1% of unrestricted sites. The script enumerates candidate negatives by iterating over a Python set of protein accessions, whose order depends on the interpreter's string hashing, so a rerun without a fixed hash seed samples different unrestricted negatives; the construction files used here therefore define the mouse constructions. Clustering the S/T proteins with CD-HIT at 40% identity (-c 0.4 -n 2) gave 5,820 clusters, and three splits (seeds 0–2) assigned whole clusters to training, validation and test partitions with targets of 10% of sites for test and for validation. The three constructions share the assignment. Each test partition holds 683–742 proteins, on average 15,096 sites of the unrestricted construction and 12,103 of the threshold-sampled one. The ratio-matched training and validation partitions keep the unrestricted positives and draw, uniformly from the unrestricted negatives of the same partition, as many negatives as the threshold-sampled partition holds, with sampling seeds $1000 + s$ and $2000 + s$ for split $s$. Supplementary Table 17b gives the composition of the training partitions.

##### *Results*

Supplementary Table 17a gives all six cells. On the unrestricted test, the ESM-2 contribution was −0.2117 (95% interval −0.2245 to −0.1982) after threshold-sampled training, negative in all three splits, and +0.0206 (+0.0165 to +0.0248) after unrestricted training, positive in all three. ΔAUPRC followed (−0.4115 and +0.0413). After ratio-matched training the contribution was +0.0204 (+0.0163 to +0.0254), positive in every split and within 0.005 of the unrestricted value in each. On the threshold-sampled test, the contribution was +0.0096 (−0.0172 to +0.0332) after threshold-sampled training, positive in two of three splits, against +0.0278 after unrestricted and +0.0249 after ratio-matched training. After threshold-sampled training, the real embedding scored above its permuted copy on the threshold-sampled test in all three splits (permuted ΔAUROC −0.1276) and below it on the unrestricted test in all three (permuted −0.1179). After unrestricted or ratio-matched training (UT, UU, MT and MU), the absolute mean ΔAUROC of the permuted features was at most 0.0058 across these four cells, and at most 0.0138 in a single split; the real embedding beat its permuted copy in every split.

##### *Pre-specified reading*

The decision rule reports the first of four rows whose condition holds. Row A requires the TT interval to lie above zero and the TU interval below zero; the TT interval includes zero, so row A does not hold. Row B requires the TU interval below zero and the UU interval above zero; both hold, so the observed row is B. The matched contribution was read with the rule of the human control: it is positive in all three splits and its mean (+0.0204) is closer to the unrestricted mean (+0.0206) than to the threshold-sampled mean (−0.2117), which is the reading that class ratio and training-set size alone do not explain the contrast. The design also recorded a prediction before any split was made. Before splitting, pure-positive proteins accounted for 14.7% of sites in the threshold-sampled mouse construction, against 3.9% of training sites in human phosphorylation S/T, and the design predicted from this a larger TU harm than the −0.027 of human phosphorylation S/T. The subsequent mean across training partitions was also 14.7%. The observed −0.212 agrees with that prediction. One comparison cannot by itself establish the across-task relation behind it.

##### *The label of row B*

The design fixed a label for each row as well as its condition, and it required the label of the observed row to be reported. The label fixed for row B reads: “Training-construction effect replicated; the threshold-sampled test does not hide it.” We report it here as fixed. Its first clause describes the result. Its second clause, read once the results were known, can be taken to say that the threshold-sampled test reveals the harm, which it does not: the TT interval includes zero, so that test shows neither a clear benefit, as in all eight human tasks, nor the harm seen on the unrestricted test. In the main text we therefore describe the result as a replication of the training-construction effect on an independent source, in which a benefit on threshold-sampled tests was not established, and not as a full replication. This is an interpretive correction to the wording of the label, made after the results were known. It changes neither the condition, nor the observed row, nor any analysis, and the text of the fixed design is kept unchanged.

##### *Limits*

The mouse experiment covers one modification type, one feature and one architecture, and it shares the feature model and the training code with the human experiments. It therefore tests whether the result depends on the source of the annotations, not on the model. Its negatives, like those of the human reconstructions, are unannotated candidate sites, not sites shown to be unmodified. The source records sites detected in a tissue atlas, so annotation depth there also reflects how abundant and detectable a protein is in these tissues. The TT interval includes modest harm, no effect and a modest benefit. Restricting candidate negatives to residues covered by peptides observed in the same experiments would give negatives with direct observational support; it needs the search-level outputs and would have its own design, fixed in advance.

### Supplementary Figures

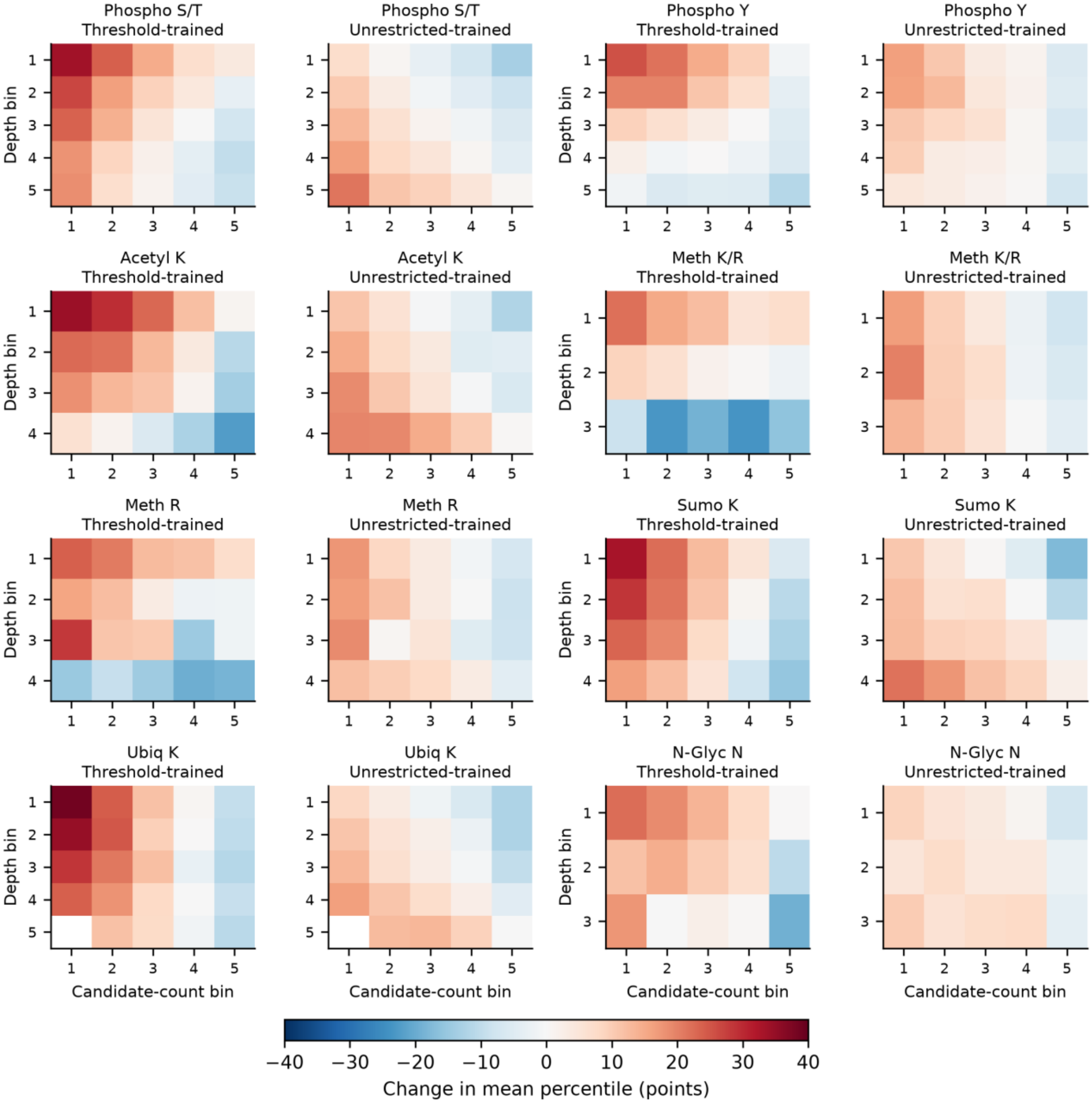


**Supplementary Fig. 1 | Annotation depth crossed with full-sequence candidate count for ESM-2, evaluated on unrestricted test sites.** Each task has a threshold-trained panel on the left and an unrestricted-trained panel on the right. Rows run from shallow to deep annotation bins; columns run from low to high full-sequence candidate counts. Colours show the mean change in score percentile in points, averaged over three splits; red denotes upward and blue downward movement after adding the protein vector. Ranks are calculated within each task and split before binning. The shared colour scale includes all plotted values. Supplementary Note 2 describes the bin definitions and the limits of the size adjustment.

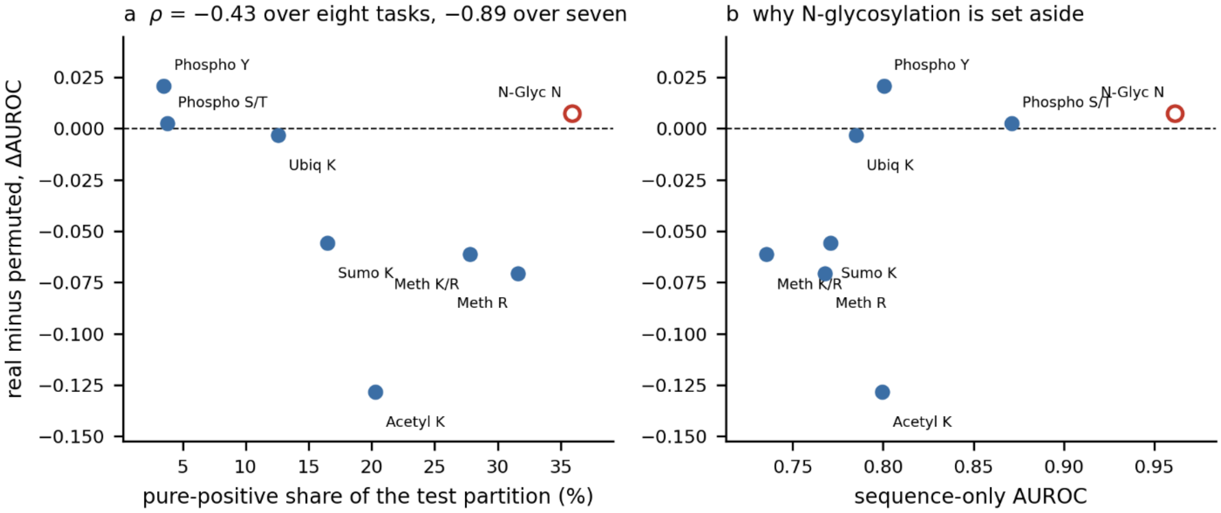



**Supplementary Fig. 2 | The permutation margin against test-partition homogeneity, and why N-glycosylation is set aside**

(a) Real minus permuted ΔAUROC for the interaction embedding, trained on threshold-sampled data and evaluated on the unrestricted test (TU), against the pure-positive share of the test partition. The rank correlation is −0.43 over all eight tasks and −0.89 over the seven that remain when N-glycosylation is set aside. (b) The same margins against the sequence-only AUROC of each task. N-glycosylation is an endpoint on that axis at 0.9615: a local sequon accounts for almost all of the signal, so a protein-level feature has little room to move the ranking in either direction, which is the ground on which the task is set aside here and throughout. It is drawn open rather than removed so that its position can be read directly.

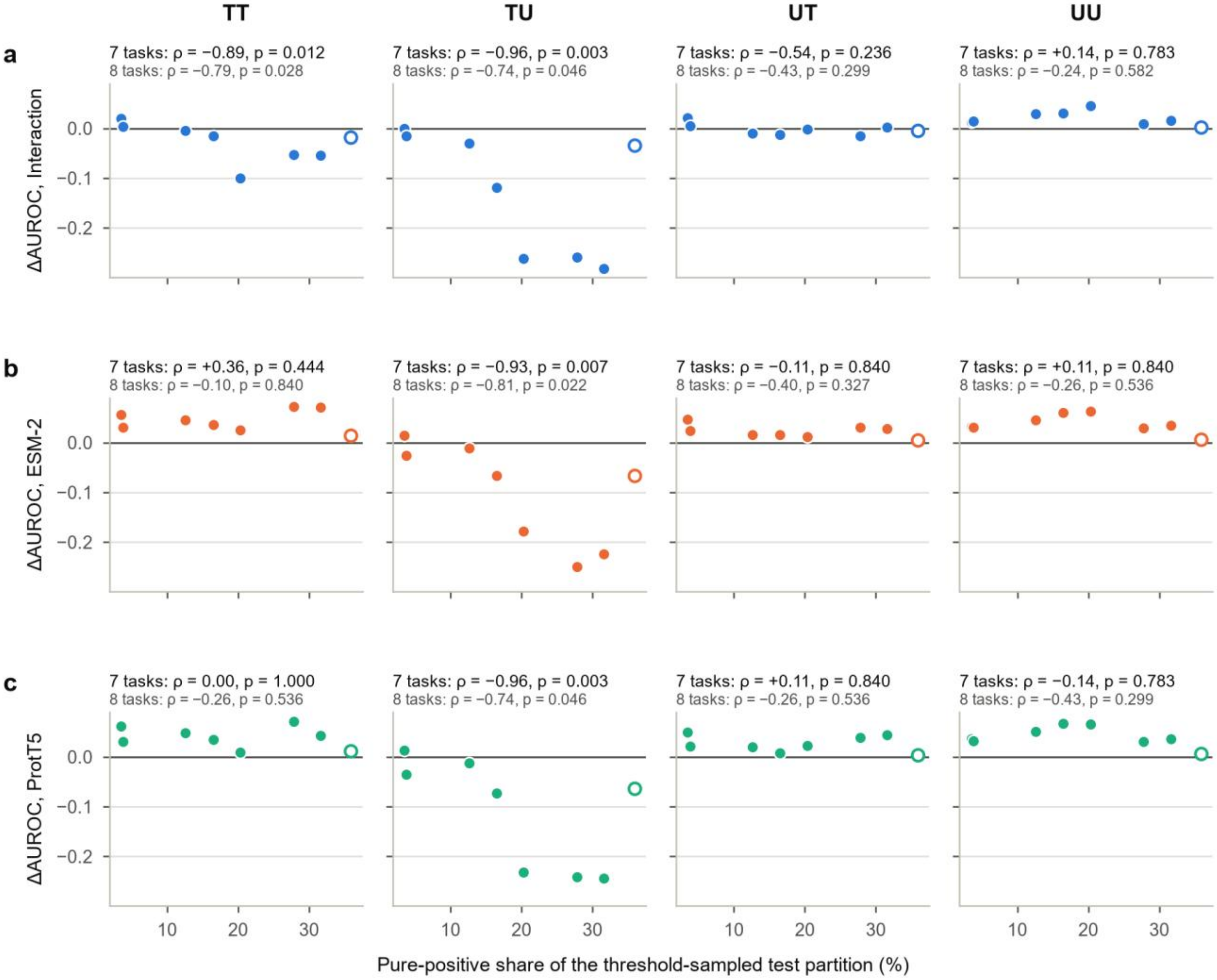


**Supplementary Fig. 3 | Dose–response in all four cells for all three protein-level features.** Change in AUROC from adding each feature (rows: a, interaction; b, ESM-2; c, ProtT5) against the pure-positive share of each task's threshold-sampled test partition, in TT, TU, UT and UU (columns). Each point is a task mean over three protein-disjoint splits with two initialisations each; N-glycosylation is drawn open. Above each panel are Spearman's $\rho$ and its exact two-sided permutation $p$, over the seven tasks that set N-glycosylation aside (black) and over all eight (grey). The share is a property of the task, so the same $x$ values appear in every panel. Only TU shows a negative association for all three features ($\rho = -0.93$ to $-0.96$ over seven tasks).

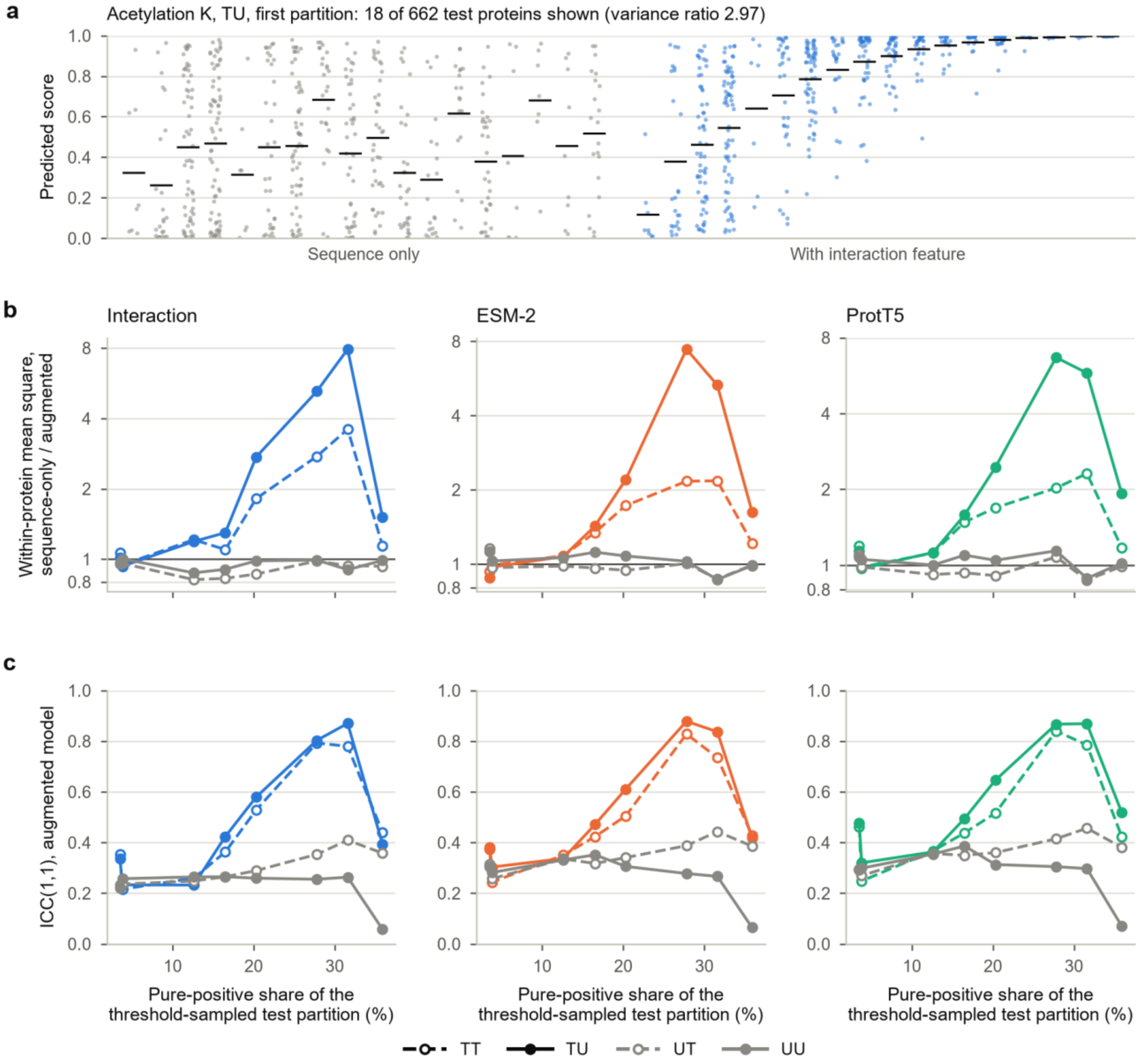


**Supplementary Fig. 4 | Within-protein variance ratio and intraclass correlation in all four cells.** a, A worked example: predicted scores of the sequence-only model (grey) and of the model with the interaction feature (blue) for 18 of the 662 acetylation K test proteins with at least five sites, in TU, first split. The 18 proteins are spaced evenly through the ranking by mean augmented score and appear in the same order in both groups; black bars mark protein means. With the feature, scores move apart between proteins and together within them: the within-protein mean square falls by a factor of 2.97, and ICC(1,1) rises from 0.04 to 0.56. b, Ratio of the within-protein mean squares of predicted scores, sequence-only over augmented, formed from means over three protein-disjoint splits (log scale). A value of 1 means that the feature leaves within-protein variation unchanged. c, ICC(1,1) of the augmented model's scores, mean over splits (Supplementary Note 8). In b and c, columns show the interaction, ESM-2 and ProtT5 features. Colour gives the training construction (feature colour, threshold-sampled; grey, unrestricted); line style and fill give the test construction (dashed and open, threshold-sampled; solid and filled, unrestricted). Each point is a task, placed at the pure-positive share of its threshold-sampled test partition, and is computed over test proteins with at least five sites. Neither statistic uses labels, and neither identifies protein-level use: rescaling every score of the augmented model changes the ratio without changing any ranking. Both are descriptive. After unrestricted training the ratio stays between 0.82 and 1.16. After threshold training it reaches 3.60 (interaction), 2.17 (ESM-2) and 2.31 (ProtT5) on the threshold-sampled test, and 7.91, 7.44 and 6.68 on the unrestricted test.

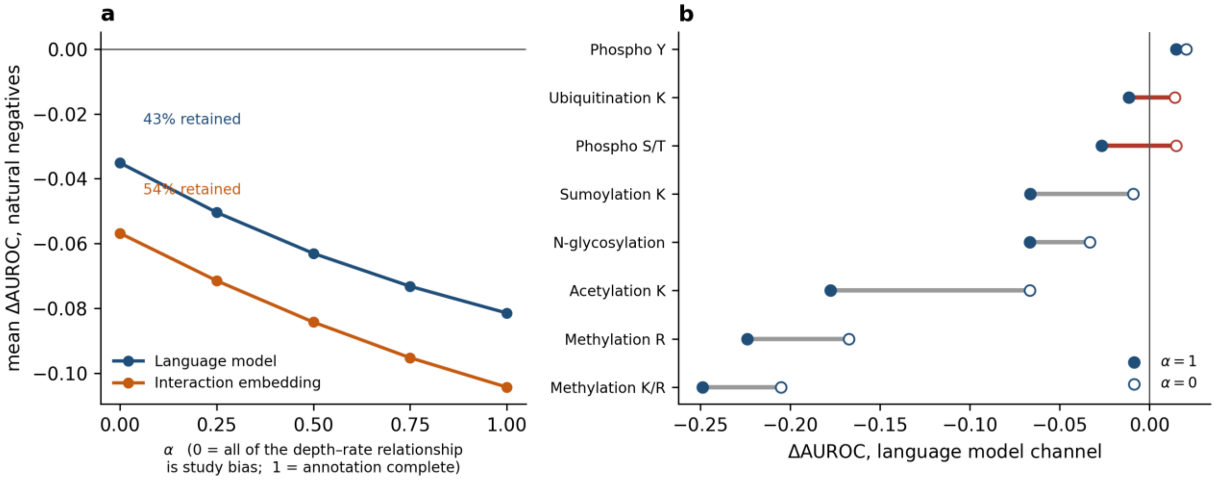


**Supplementary Fig. 5 | False-negative sensitivity of the unrestricted-test comparison.** (a) Mean ΔAUROC against $\alpha$, the fraction of the observed depth–rate relationship treated as biology rather than study bias, for both feature families; the two nested methylation tasks are collapsed into a single unit, so means are over seven units. $\alpha = 1$ imputes no sites and recovers the values reported in the main text. (b) Per task, the interval between $\alpha = 1$ (filled) and $\alpha = 0$ (open) for the ESM-2 feature, ordered by the former. Intervals shown in red cross zero. Threshold-sampled training, protein-disjoint evaluation, mean over three splits and 200 label draws.

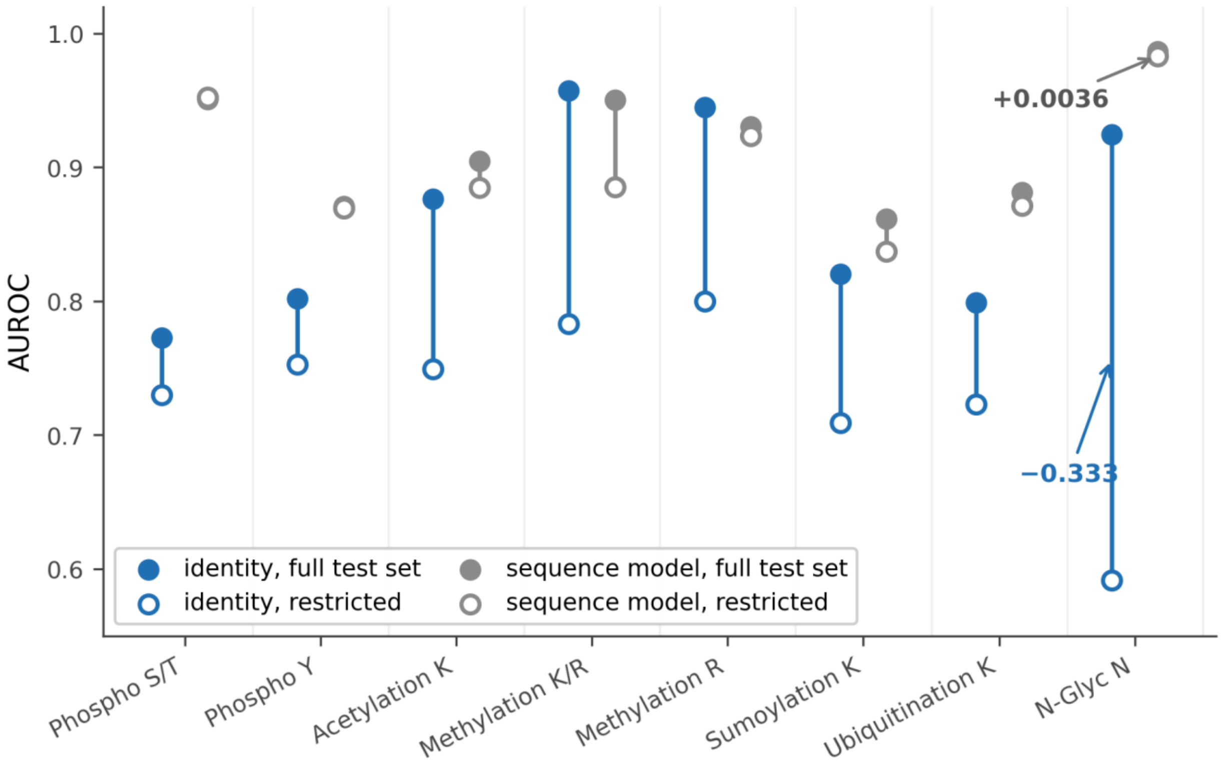


**Supplementary Fig. 6 | Identity baseline against the sequence model, on the full published test set and after removing sites on label-homogeneous or unseen training proteins.** Lines connect the two values of each series. The identity baseline exceeds the sequence model on both methylation tasks, and the restriction collapses it while leaving the sequence model near-flat. The cluster-bootstrap interval on the difference of the two declines excludes zero in all eight tasks.

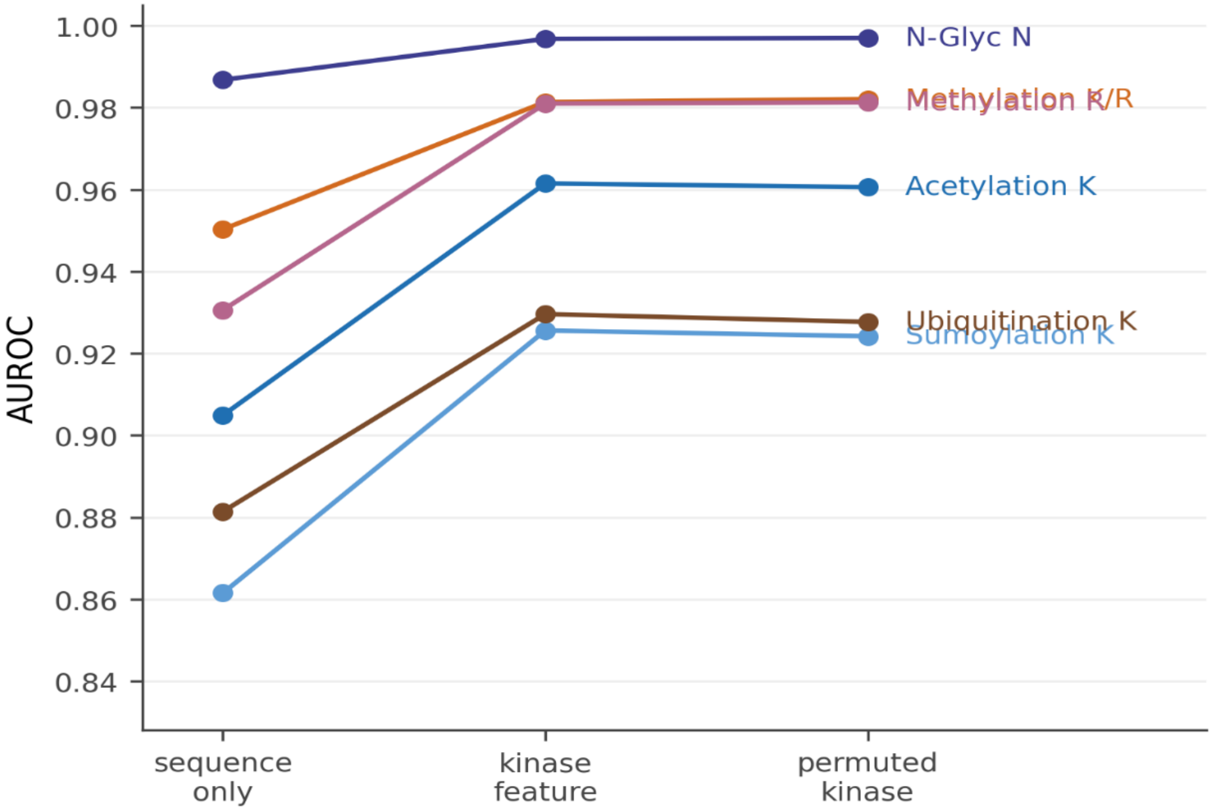


**Supplementary Fig. 7 | Permutation control under the published protocol.** Each line follows one PTM task from the sequence-only baseline through the real kinase feature to a version of that feature permuted across proteins. The real and permuted points coincide; the permutation recovers 96.2–102.3% of the gain (mean 99.4%). This experiment uses a threshold-sampled test partition. As shown in Fig. 2, a clean permutation result under that construction does not by itself establish that a feature is being used for its content.

### Supplementary Tables

**Supplementary Table 1 | Percentage of training sites residing on label-homogeneous proteins and on pure-positive proteins.** “Published” is the released training data; “Threshold-sampled” and “Unrestricted” are our reconstructions from identical positives and reference sequences differing only in whether the ≥10-site donor threshold is applied. The two definitions coincide except in phosphorylation Y, where 38.4% of training sites lie on all-negative proteins — homogeneous by chance rather than by construction, the donor threshold there being evaluated on merged phosphorylation so that many donors carry serine and threonine sites but no tyrosine — and marginally in methylation R, where they differ by 2.5 points for the same reason. The threshold-sampled, Δ and unrestricted columns are computed against the pure-positive definition, which is the quantity the donor threshold controls.

| PTM task | Published, homogeneous | Published, pure-positive | Threshold-sampled (≥10) | Δ | Unrestricted (no threshold) |
| --- | --- | --- | --- | --- | --- |
| Phosphorylation S/T | 4.4 | 4.4 | 4.0 | −0.4 | 0.0 |
| Phosphorylation Y | 40.8 | 2.4 | 3.6 | +1.2 | 0.4 |
| Acetylation K | 22.5 | 22.5 | 20.9 | −1.6 | 0.1 |
| Methylation K/R | 25.2 | 25.2 | 25.5 | +0.3 | 0.1 |
| Methylation R | 32.3 | 29.8 | 29.6 | −0.2 | 0.2 |
| Sumoylation K | 17.9 | 17.9 | 17.2 | −0.7 | 0.0 |
| Ubiquitination K | 13.5 | 13.5 | 12.5 | −1.0 | 0.1 |
| N-Glycosylation N | 38.3 | 38.3 | 37.5 | −0.8 | 0.1 |
| Mean | 24.4 | 19.3 | 18.9 | −0.4 | 0.1 |

**Supplementary Table 2 | ΔAUROC from adding the interaction feature, by task, averaged over three protein-disjoint splits with two initialisations each.** “Test homog.” is the proportion of sites in the threshold-sampled test partition lying on pure-positive proteins; the corresponding figure for the unrestricted test partition is 0.0–0.3% in every task. Tasks are ordered by that quantity. The four value columns are the four cells of Table 1, named by training construction, then test construction (T, threshold-sampled; U, unrestricted).

| PTM task | Test homog. | TT | TU | UT | UU |
| --- | --- | --- | --- | --- | --- |
| Phosphorylation Y | 3.5% | +0.0191 | −0.0001 | +0.0210 | +0.0131 |
| Phosphorylation S/T | 3.8% | +0.0029 | −0.0152 | +0.0045 | +0.0145 |
| Ubiquitination K | 12.6% | −0.0049 | −0.0294 | −0.0101 | +0.0287 |
| Sumoylation K | 16.5% | −0.0148 | −0.1196 | −0.0131 | +0.0309 |
| Acetylation K | 20.3% | −0.1003 | −0.2616 | −0.0021 | +0.0458 |
| Methylation K/R | 27.8% | −0.0530 | −0.2585 | −0.0150 | +0.0087 |
| Methylation R | 31.6% | −0.0545 | −0.2817 | +0.0025 | +0.0161 |
| N-Glycosylation N | 35.9% | −0.0185 | −0.0339 | −0.0040 | +0.0022 |
| Mean | — | −0.0280 | −0.1250 | −0.0020 | +0.0200 |

**Supplementary Table 3 | As Supplementary Table 2, for frozen mean-pooled ESM-2 650M embeddings.** Every task gains in TT, UT and UU; seven of eight lose in TU.

| PTM task | Test homog. | TT | TU | UT | UU |
|---|---|---|---|---|---|
| Phosphorylation Y | 3.5% | +0.0564 | +0.0149 | +0.0465 | +0.0324 |
| Phosphorylation S/T | 3.8% | +0.0311 | −0.0266 | +0.0236 | +0.0308 |
| Ubiquitination K | 12.6% | +0.0453 | −0.0114 | +0.0162 | +0.0452 |
| Sumoylation K | 16.5% | +0.0356 | −0.0663 | +0.0163 | +0.0600 |
| Acetylation K | 20.3% | +0.0247 | −0.1776 | +0.0119 | +0.0628 |
| Methylation K/R | 27.8% | +0.0725 | −0.2488 | +0.0305 | +0.0293 |
| Methylation R | 31.6% | +0.0704 | −0.2238 | +0.0278 | +0.0341 |
| N-Glycosylation N | 35.9% | +0.0141 | −0.0666 | +0.0050 | +0.0059 |
| Mean | — | +0.0437 | −0.1008 | +0.0222 | +0.0376 |

**Supplementary Table 4 | ΔAUROC and ΔAUPRC of the frozen mean-pooled ProtT5-XL-U50 feature against the sequence-only baseline, by task and by cell (named as in Table 1); the counterpart of Supplementary Table 3 for the second language model.** Means over three protein-disjoint splits and two initialisations. Both test constructions use shared protein-to-partition assignments and share no protein with training; negative donor support can differ between constructions. TT is the configuration in current use, and TU scores the same trained ensembles on the unrestricted test. Per task, the two language models agree in TU to a median absolute difference of 0.007 AUROC (Pearson $r = 0.99$, maximum difference 0.054 on acetylation K), despite a raw mean pairwise cosine similarity of 0.869 for ESM-2 against 0.407 for ProtT5.

**AUROC**

| PTM task | TT | TU | UT | UU |
|---|---|---|---|---|
| Phosphorylation S/T | +0.0307 | −0.0346 | +0.0217 | +0.0317 |
| Phosphorylation Y | +0.0621 | +0.0133 | +0.0493 | +0.0360 |
| Ubiquitination K | +0.0484 | −0.0127 | +0.0198 | +0.0505 |
| Sumoylation K | +0.0351 | −0.0735 | +0.0075 | +0.0677 |
| Acetylation K | +0.0088 | −0.2318 | +0.0225 | +0.0660 |
| Methylation K/R | +0.0716 | −0.2414 | +0.0391 | +0.0301 |
| Methylation R | +0.0429 | −0.2431 | +0.0446 | +0.0358 |
| N-Glycosylation N | +0.0114 | −0.0631 | +0.0034 | +0.0066 |
| **Mean** | **+0.0389** | **−0.1109** | **+0.0260** | **+0.0406** |

**AUPRC**

| PTM task | TT | TU | UT | UU |
|---|---|---|---|---|
| Phosphorylation S/T | +0.0573 | −0.1616 | +0.0373 | +0.0781 |
| Phosphorylation Y | +0.1424 | +0.0032 | +0.0961 | +0.0716 |
| Ubiquitination K | +0.0843 | −0.0370 | +0.0341 | +0.1206 |
| Sumoylation K | +0.0584 | −0.1227 | +0.0033 | +0.1164 |
| Acetylation K | +0.0337 | −0.2229 | +0.0357 | +0.1649 |
| Methylation K/R | +0.1139 | −0.2207 | +0.0263 | +0.0583 |
| Methylation R | +0.0536 | −0.2370 | +0.0358 | +0.0735 |
| N-Glycosylation N | +0.0328 | −0.1273 | +0.0103 | +0.0367 |
| **Mean** | **+0.0720** | **−0.1408** | **+0.0349** | **+0.0900** |

**Supplementary Table 5 | Prediction of log(1 + merged-type annotation depth) after a linear candidate-count adjustment.** Each row uses the same proteins and five outer folds for both feature families. The candidate-count column reports held-out $R^2$ for a linear predictor based on log(1 + full-sequence candidate count). The residual columns report held-out $R^2$ for ridge prediction of the remaining target after that linear model, with the adjustment fitted inside each outer training fold. Entries are means of fold-specific $R^2$ values. Residual and raw $R^2$ use different targets and denominators; the columns are not additive variance components. Protein counts and raw feature-probe results are given in Methods and Results.

| Merged type | Candidate count alone | Interaction embedding, residual $R^2$ | Language model embedding, residual $R^2$ |
|---|---|---|---|
| Phosphorylation | 0.240 | 0.197 | 0.487 |
| Methylation | 0.056 | 0.123 | 0.237 |
| Acetylation | 0.080 | 0.258 | 0.351 |
| Ubiquitination | 0.215 | 0.180 | 0.255 |
| Sumoylation | 0.108 | 0.180 | 0.240 |
| N-Glycosylation | 0.202 | 0.137 | 0.372 |

**Supplementary Table 6 | AUROC on the authors’ current release, which uses a protein-level split but retains the sampling threshold.** Values are means over two validation-split seeds with two initialisations each; sample standard deviations are ≤0.035 in all cells. “Homog. sites” is the percentage of training sites residing on label-homogeneous proteins; the corresponding percentage of training proteins is 35.4–96.6%. No test protein appears in any training partition.

| PTM task | Homog. sites | Baseline | +Interaction | Permuted | Δ(interaction) | Δ(permuted) |
|---|---|---|---|---|---|---|
| Phosphorylation S/T | 4.4% | 0.9201 | 0.9173 | 0.8971 | −0.0028 | −0.0230 |
| Phosphorylation Y | 4.1% | 0.8465 | 0.8505 | 0.8371 | +0.0040 | −0.0095 |
| Acetylation K | 24.5% | 0.8769 | 0.7701 | 0.7771 | −0.1067 | −0.0998 |
| Methylation K | 9.3% | 0.7020 | 0.6424 | 0.5309 | −0.0596 | −0.1711 |
| Methylation R | 8.8% | 0.8039 | 0.7586 | 0.7032 | −0.0453 | −0.1008 |
| Sumoylation K | 20.4% | 0.8671 | 0.8367 | 0.8263 | −0.0304 | −0.0408 |
| Ubiquitination K | 13.5% | 0.8538 | 0.8459 | 0.8163 | −0.0079 | −0.0375 |
| N-Glycosylation N | 39.3% | 0.9850 | 0.9821 | 0.9431 | −0.0029 | −0.0419 |
| Mean | 15.5% | 0.8569 | 0.8255 | 0.7914 | −0.0315 | −0.0655 |

**Supplementary Table 7 | Sensitivity to missing positive annotations for threshold-trained models evaluated on unrestricted test sites.** Values average three protein-disjoint splits and 200 label draws. Ceiling is the mean maximum reachable inflation across splits; burden is the expected fraction of test sites re-labelled at $\alpha = 0$. $\lambda$ is the target ratio of true to observed positive counts. A dagger marks a target not reached in at least one split; that split is evaluated at its $\alpha = 0$ ceiling before averaging. Retained is ΔAUROC at $\alpha = 0$ divided by its $\alpha = 1$ value, reported only when the original loss exceeds 0.01 and both values are negative. Merged methylation depth counts each annotated position once.

**ESM-2 embedding**

| PTM task | Ceiling | Burden at $\alpha=0$ | ΔAUROC $\alpha=1$ | $\lambda=1.10$ | $\lambda=1.25$ | $\lambda=1.50$ | ΔAUROC $\alpha=0$ | Retained |
| --- | --- | --- | --- | --- | --- | --- | --- | --- |
| Methylation K/R | 1.16× | 2.6% | −0.2488 | −0.2199 | −0.2052† | −0.2052† | −0.2052 | 82% |
| Methylation R | 1.23× | 3.8% | −0.2238 | −0.1970 | −0.1674† | −0.1674† | −0.1674 | 75% |
| Acetylation K | 1.73× | 12.2% | −0.1776 | −0.1563 | −0.1289 | −0.0926 | −0.0666 | 37% |
| N-Glycosylation N | 1.30× | 5.0% | −0.0666 | −0.0525 | −0.0357† | −0.0331† | −0.0331 | 50% |
| Sumoylation K | 2.04× | 17.1% | −0.0663 | −0.0581 | −0.0473 | −0.0327 | −0.0090 | 14% |
| Phosphorylation S/T | 1.70× | 11.9% | −0.0266 | −0.0210 | −0.0122 | +0.0029 | +0.0147 | — |
| Ubiquitination K | 1.71× | 16.1% | −0.0114 | −0.0073 | −0.0013 | +0.0076 | +0.0141 | — |
| Phosphorylation Y | 1.14× | 2.3% | +0.0149 | +0.0193 | +0.0204† | +0.0204† | +0.0204 | — |

**Interaction embedding**

| PTM task | Ceiling | Burden at $\alpha=0$ | ΔAUROC $\alpha=1$ | $\lambda=1.10$ | $\lambda=1.25$ | $\lambda=1.50$ | ΔAUROC $\alpha=0$ | Retained |
| --- | --- | --- | --- | --- | --- | --- | --- | --- |
| Methylation K/R | 1.16× | 2.6% | −0.2585 | −0.2314 | −0.2179† | −0.2179† | −0.2179 | 84% |
| Methylation R | 1.23× | 3.8% | −0.2817 | −0.2515 | −0.2184† | −0.2184† | −0.2184 | 78% |
| Acetylation K | 1.73× | 12.2% | −0.2616 | −0.2334 | −0.1985 | −0.1545 | −0.1242 | 47% |
| N-Glycosylation N | 1.30× | 5.0% | −0.0339 | −0.0271 | −0.0186† | −0.0176† | −0.0176 | 52% |
| Sumoylation K | 2.04× | 17.1% | −0.1196 | −0.1069 | −0.0909 | −0.0693 | −0.0365 | 30% |
| Phosphorylation S/T | 1.70× | 11.9% | −0.0152 | −0.0121 | −0.0078 | −0.0012 | +0.0034 | — |
| Ubiquitination K | 1.71× | 16.1% | −0.0294 | −0.0255 | −0.0204 | −0.0133 | −0.0086 | 29% |
| Phosphorylation Y | 1.14× | 2.3% | −0.0001 | +0.0028 | +0.0038† | +0.0038† | +0.0038 | — |

**Supplementary Table 8 | Label homogeneity across benchmarks.**

| Benchmark | Task | Proteins | Sites | Pos. rate | Homog. proteins | Homog. sites | Pure-pos. sites | Median sites/protein |
| --- | --- | --- | --- | --- | --- | --- | --- | --- |
| MusiteDeep | Phospho S/T + Y | 36,310 | 3,041,921 | 0.048 | 0.1% | 0.0% | 0.0% | 61 |
| DeepMVP, earlier release | Phospho S/T | 13,151 | 606,554 | 0.268 | 59.4% | 4.4% | 4.4% | 6 |
| | Phospho Y | 6,778 | 95,226 | 0.105 | 56.7% | 40.8% | 2.4% | 10 |
| | Acetyl K | 6,519 | 68,570 | 0.429 | 86.5% | 22.5% | 22.5% | 2 |
| | Meth K/R | 5,438 | 45,046 | 0.316 | 96.5% | 25.2% | 25.2% | 2 |
| | Meth R | 3,634 | 21,714 | 0.399 | 94.8% | 32.3% | 29.8% | 1 |
| | Sumo K | 6,156 | 80,426 | 0.435 | 80.6% | 17.9% | 17.9% | 3 |
| | Ubiq K | 11,456 | 204,062 | 0.468 | 67.7% | 13.5% | 13.5% | 5 |
| | N-Glyc N | 2,809 | 14,933 | 0.474 | 96.3% | 38.3% | 38.3% | 1 |
| This work, unrestricted | Phospho S/T | 13,347 | 1,084,644 | 0.167 | 0.1% | 0.0% | 0.0% | 57 |
| | Phospho Y | 4,784 | 66,852 | 0.167 | 2.8% | 0.4% | 0.4% | 11 |
| | Acetyl K | 6,745 | 196,314 | 0.167 | 0.4% | 0.0% | 0.0% | 20 |
| | Meth K/R | 5,684 | 94,800 | 0.167 | 1.0% | 0.1% | 0.1% | 13 |
| | Meth R | 3,824 | 57,708 | 0.167 | 1.6% | 0.3% | 0.3% | 11 |
| | Sumo K | 6,353 | 233,226 | 0.167 | 0.1% | 0.0% | 0.0% | 26 |
| | Ubiq K | 11,652 | 456,873 | 0.232 | 0.6% | 0.1% | 0.1% | 28 |
| | N-Glyc N | 2,977 | 47,190 | 0.167 | 1.3% | 0.1% | 0.1% | 11 |

Computed from released training files with a single script, which reproduces the corresponding output of our own audit tool on the DeepMVP release. A protein is label-homogeneous when every one of its candidate sites carries the same label, and pure-positive when they are all positive. MusiteDeep annotates full-length sequences and treats every unmarked residue of the target type as a negative, so a protein contributes negatives whatever its annotation depth; its two phosphorylation files are pooled here because they share proteins. The earlier DeepMVP release restricts negatives to proteins carrying at least ten sites of the merged modification type, which is what produces both the homogeneous fraction and the low median site count. Our unrestricted reconstruction removes the threshold and changes nothing else. The figures for that reconstruction are computed over the complete dataset, whereas Supplementary Table 1 reports its training partition, which is why acetylation K and methylation R differ between the two by 0.1 point.

**Supplementary Table 9 | AUROC of the protein-identity-only classifier and of the sequence-only model, on the full published test set and after removing sites on label-homogeneous training proteins.** The identity classifier scores each site by its protein’s training positive rate and reads no amino acids. The restricted subset excludes sites on proteins that are label-homogeneous in training and on proteins absent from training. Bootstrap confidence intervals for every cell are given in Supplementary Table 10.

| PTM task | Identity, full | Identity, restricted | Sequence, full | Sequence, restricted |
| --- | --- | --- | --- | --- |
| Phosphorylation S/T | 0.7729 | 0.7300 | 0.9510 | 0.9524 |
| Phosphorylation Y | 0.8020 | 0.7527 | 0.8710 | 0.8696 |
| Acetylation K | 0.8765 | 0.7494 | 0.9049 | 0.8847 |
| Methylation K/R | 0.9571 | 0.7830 | 0.9503 | 0.8854 |
| Methylation R | 0.9450 | 0.8001 | 0.9306 | 0.9233 |
| Sumoylation K | 0.8201 | 0.7092 | 0.8615 | 0.8370 |
| Ubiquitination K | 0.7990 | 0.7229 | 0.8814 | 0.8712 |
| N-Glycosylation N | 0.9247 | 0.5914 | 0.9868 | 0.9832 |
| Mean decline | — | 0.132 | — | 0.016 |

**Supplementary Table 10 | AUROC with 95% cluster-bootstrap intervals, 2,000 resamples of whole proteins.** Corresponds to Supplementary Table 9.

| PTM task | Identity, full | Identity, restricted | Sequence, full | Sequence, restricted |
| --- | --- | --- | --- | --- |
| Phosphorylation S/T | 0.7729 (0.7649–0.7809) | 0.7300 (0.7207–0.7393) | 0.9510 (0.9484–0.9537) | 0.9524 (0.9497–0.9551) |
| Phosphorylation Y | 0.8020 (0.7836–0.8197) | 0.7527 (0.7263–0.7779) | 0.8710 (0.8562–0.8858) | 0.8696 (0.8511–0.8885) |
| Acetylation K | 0.8765 (0.8578–0.8955) | 0.7494 (0.7159–0.7858) | 0.9049 (0.8963–0.9131) | 0.8847 (0.8729–0.8952) |
| Methylation K/R | 0.9571 (0.9444–0.9665) | 0.7830 (0.7310–0.8200) | 0.9503 (0.9402–0.9592) | 0.8854 (0.8548–0.9107) |
| Methylation R | 0.9450 (0.9278–0.9608) | 0.8001 (0.7403–0.8554) | 0.9306 (0.9132–0.9456) | 0.9233 (0.8924–0.9472) |
| Sumoylation K | 0.8201 (0.8077–0.8316) | 0.7092 (0.6931–0.7252) | 0.8615 (0.8528–0.8700) | 0.8370 (0.8257–0.8473) |
| Ubiquitination K | 0.7990 (0.7908–0.8066) | 0.7229 (0.7126–0.7331) | 0.8814 (0.8768–0.8862) | 0.8712 (0.8658–0.8762) |
| N-Glycosylation N | 0.9247 (0.9055–0.9417) | 0.5914 (0.5391–0.6400) | 0.9868 (0.9808–0.9918) | 0.9832 (0.9759–0.9893) |

**Supplementary Table 11 | Declines on the restricted subset and the paired difference between them, with 95% cluster-bootstrap intervals.** The interval on the difference excludes zero in all eight tasks. The final column gives the number of test proteins, the number of test sites, and the proportion of sites retained in the restricted subset.

| PTM task | Identity decline | Sequence decline | Difference (identity − sequence) | n proteins / sites / restricted |
| --- | --- | --- | --- | --- |
| Phosphorylation S/T | +0.0429 (+0.0402/+0.0457) | −0.0013 (−0.0021/−0.0006) | +0.0443 (+0.0415/+0.0472) | 7496 / 36154 / 92.0% |
| Phosphorylation Y | +0.0493 (+0.0266/+0.0731) | +0.0014 (−0.0101/+0.0124) | +0.0480 (+0.0230/+0.0738) | 1743 / 2228 / 61.2% |
| Acetylation K | +0.1271 (+0.1084/+0.1461) | +0.0202 (+0.0151/+0.0258) | +0.1069 (+0.0879/+0.1259) | 2290 / 6544 / 73.7% |
| Methylation K/R | +0.1741 (+0.1432/+0.2190) | +0.0650 (+0.0445/+0.0890) | +0.1091 (+0.0787/+0.1515) | 1310 / 3160 / 59.7% |
| Methylation R | +0.1450 (+0.1041/+0.1936) | +0.0073 (−0.0102/+0.0287) | +0.1376 (+0.0977/+0.1838) | 829 / 1922 / 60.7% |
| Sumoylation K | +0.1109 (+0.1019/+0.1202) | +0.0245 (+0.0201/+0.0295) | +0.0864 (+0.0770/+0.0961) | 2422 / 7776 / 80.0% |
| Ubiquitination K | +0.0761 (+0.0717/+0.0809) | +0.0103 (+0.0084/+0.0120) | +0.0658 (+0.0612/+0.0704) | 6013 / 21208 / 85.5% |
| N-Glycosylation N | +0.3333 (+0.2907/+0.3825) | +0.0036 (+0.0013/+0.0065) | +0.3298 (+0.2878/+0.3781) | 682 / 1574 / 59.2% |
| Mean | +0.1323 | +0.0164 | +0.1160 | — |

**Supplementary Table 12 | Permutation control under the published protocol.** Kinase–substrate vectors were permuted across proteins with all other settings fixed. Phosphorylation tasks are omitted because the kinase–substrate scores are themselves predictions of phosphorylation. On those two tasks the feature would not be a protein-level prior competing with a sequence model, it would be a second predictor of the quantity being predicted, and a permutation control on it would not test what the control is for. Intervals are percentile bootstrap over test sites, 2,000 resamples, paired within task; this is the one table whose intervals were not recomputed by protein-level resampling, because the quantity is a ratio of gains within a single test partition rather than a comparison across subsets. Five of the six intervals on the recovery ratio include 100% and none approaches 0%.

| PTM task | Baseline | Real | Permuted | Recovered | 95% CI |
| --- | --- | --- | --- | --- | --- |
| Acetylation K | 0.9049 | 0.9615 | 0.9606 | 98.5% | 95.7–101.0 |
| Methylation K/R | 0.9503 | 0.9814 | 0.9821 | 102.3% | 96.8–108.5 |
| Methylation R | 0.9306 | 0.9810 | 0.9813 | 100.6% | 97.8–103.6 |
| Sumoylation K | 0.8615 | 0.9256 | 0.9242 | 97.7% | 94.9–100.5 |
| Ubiquitination K | 0.8814 | 0.9296 | 0.9277 | 96.2% | 94.0–98.4 |
| N-Glycosylation N | 0.9868 | 0.9968 | 0.9970 | 101.2% | 97.0–106.9 |

**Supplementary Table 13 | Proportion of test sites whose label is determined by their protein’s training labels, and the accuracy of that determination, across sampling rules and partitioning schemes.** Values are means over the eight tasks, computed on the reconstructions rather than on the published release, and are therefore not directly comparable with the per-task accuracies quoted for that release in the text. Under protein-disjoint partitioning no test site is determinable, so lookup accuracy is not applicable (—).

| Training data | Split | Test sites determinable | Lookup accuracy |
| --- | --- | --- | --- |
| Threshold-sampled (≥10) | Site-level | 19.6% | 99.2% |
| Unrestricted (no threshold) | Site-level | 5.0% | 62.8% |
| Threshold-sampled (≥10) | Protein-disjoint | 0.0% | — |
| Unrestricted (no threshold) | Protein-disjoint | 0.0% | — |

**Supplementary Table 14 | Ratio-matched control on two real tasks with the ESM-2 feature.** The design, outcomes and decision rule were fixed before the runs (Methods). In these two tasks the threshold-sampled and unrestricted reconstructions share the positives of every training and validation partition. The matched training set keeps them and draws as many negatives as the threshold-sampled set, uniformly from the unrestricted negatives of the same partition; its validation set was built in the same way. Training sites, positive rate and the share of training sites on pure-positive proteins are means over the training partitions of the three splits. Δ is ESM-2 minus the sequence-only model trained on the same construction, for ensembles of two initialisations, averaged over three protein-disjoint splits; the range is over splits, whose values are plotted in Fig. 2g,h. U test and T test are the unrestricted and threshold-sampled test partitions, the same for all three training sets. Real > permuted counts splits in which the real feature’s AUROC on the U test exceeded that of its permuted copy. The ΔAUROC values of the threshold-sampled and unrestricted rows are those of Supplementary Table 3 (TU and TT; UU and UT). Both tasks meet the pre-specified criterion that class ratio and training-set size alone do not explain the contrast: the matched contribution is positive in every split and its mean is closer to the unrestricted than to the threshold-sampled mean. Sequence-only AUROC on the U test after threshold-sampled, matched and unrestricted training was 0.800, 0.810 and 0.817 in acetylation K and 0.871, 0.875 and 0.874 in phosphorylation S/T, so the agreement of the matched and unrestricted rows concerns the contribution of ESM-2, not absolute performance.

| Training | Training sites | Positive rate | Pure-positive sites | ΔAUROC, U test | Range over splits | ΔAUPRC, U test | Permuted ΔAUROC, U test | Real > permuted | ΔAUROC, T test |
| --- | --- | --- | --- | --- | --- | --- | --- | --- | --- |
| **Acetylation K** | | | | | | | | | |
| Threshold-sampled | 64,945 | 39.9% | 21.1% | −0.1776 | −0.219 to −0.154 | −0.1959 | −0.0544 | 0/3 | +0.0247 |
| Matched | 64,945 | 39.9% | 2.2% | +0.0646 | +0.061 to +0.067 | +0.1518 | −0.0226 | 3/3 | +0.0149 |
| Unrestricted | 156,815 | 16.5% | 0.05% | +0.0628 | +0.061 to +0.064 | +0.1591 | −0.0194 | 3/3 | +0.0119 |
| **Phosphorylation S/T** | | | | | | | | | |
| Threshold-sampled | 581,607 | 25.0% | 4.0% | −0.0266 | −0.039 to −0.016 | −0.1395 | −0.0147 | 0/3 | +0.0311 |
| Matched | 581,607 | 25.0% | 0.04% | +0.0291 | +0.027 to +0.031 | +0.0690 | −0.0104 | 3/3 | +0.0205 |
| Unrestricted | 868,933 | 16.7% | 0.01% | +0.0308 | +0.027 to +0.034 | +0.0765 | −0.0103 | 3/3 | +0.0236 |

**Supplementary Table 15 | Unrestricted test negatives recorded as sites in external databases, and the ESM-2 result after correcting for them.** Sources are UniProtKB/Swiss-Prot release 2026_03 (experimental evidence), CPLM and the PhosphoSitePlus phosphorylation dataset; a negative counts as recorded if any source lists a site of the task’s modification type at its position (Supplementary Note 6). Recorded shares are percentages of test negatives, averaged over three protein-disjoint splits; T test and U test are the threshold-sampled and unrestricted test partitions, and donor proteins carry at least ten sites of the merged modification type. ΔAUROC is ESM-2 minus the sequence-only model, both trained on threshold-sampled data and scored on the U test (TU), for the deposited ensembles, averaged over three splits; relabelled treats recorded negatives as positives and dropped removes them. The last two columns give the AUROC with which each model’s TU score separates recorded from other U test negatives; a higher value for ESM-2 would mean that the feature raises recorded sites. The seven-unit mean counts the two methylation tasks once, and the retained share is the corrected seven-unit mean divided by the original. Sources, analyses and decision rule were fixed before the databases were downloaded.

| | Negatives recorded (%) | | | | ESM-2 ΔAUROC in TU | | | Recorded vs other U test negatives (AUROC) | |
|---|---|---|---|---|---|---|---|---|---|
| **PTM task** | **T test** | **U test** | **U test, donor proteins** | **U test, other proteins** | **Original** | **Relabelled** | **Dropped** | **Sequence-only** | **ESM-2** |
| Phosphorylation S/T | 7.3 | 6.3 | 7.2 | 5.2 | −0.0266 | −0.0247 | −0.0265 | 0.636 | 0.616 |
| Phosphorylation Y | 13.6 | 14.8 | 16.1 | 11.0 | +0.0149 | +0.0160 | +0.0163 | 0.653 | 0.669 |
| Acetylation K | 15.4 | 8.2 | 15.2 | 6.6 | −0.1776 | −0.1715 | −0.1869 | 0.668 | 0.534 |
| Methylation K/R | 0.85 | 0.37 | 1.3 | 0.31 | −0.2488 | −0.2461 | −0.2491 | 0.506 | 0.409 |
| Methylation R | 0.34 | 0.09 | 0.54 | 0.05 | −0.2238 | −0.2245 | −0.2241 | 0.578 | 0.420 |
| Sumoylation K | 8.5 | 4.0 | 8.3 | 2.6 | −0.0663 | −0.0659 | −0.0678 | 0.614 | 0.568 |
| Ubiquitination K | 15.5 | 10.0 | 15.5 | 6.6 | −0.0114 | −0.0060 | −0.0105 | 0.590 | 0.597 |
| N-Glycosylation N | 0.91 | 0.45 | 1.0 | 0.39 | −0.0666 | −0.0663 | −0.0663 | 0.925 | 0.860 |
| Mean over eight tasks | | | | | −0.1008 | −0.0986 | −0.1019 | | |
| Mean over seven units | | | | | −0.0814 | −0.0791 | −0.0826 | | |
| Retained share | | | | | — | 97.2% | 101.5% | | |
| Tasks below zero | | | | | 7/8 | 7/8 | 7/8 | | |

**Supplementary Table 16 | Per-task ΔAUROC with 95% bootstrap intervals for the three protein-level features in the four cells.** Each value is the mean over three protein-disjoint splits of the per-split ΔAUROC, the feature minus the sequence-only model trained and tested on the same constructions, as in Supplementary Tables 2–4. The interval below it is the 2.5th to 97.5th percentile of the same mean over 2,000 resamples of whole test proteins, drawn from the union of the three test partitions so that a protein in more than one of them is resampled jointly (Methods and Supplementary Note 8). Table 1 counts the intervals that lie entirely above or below zero. Cells are named by training construction, then test construction (T, threshold-sampled; U, unrestricted).

| PTM task | TT | TU | UT | UU |
|---|---|---|---|---|
| **Interaction embedding** | | | | |
| Phosphorylation S/T | +0.0029<br>(−0.0012, +0.0073) | −0.0152<br>(−0.0191, −0.0111) | +0.0045<br>(+0.0006, +0.0083) | +0.0145<br>(+0.0111, +0.0181) |
| Phosphorylation Y | +0.0191<br>(+0.0101, +0.0279) | −0.0001<br>(−0.0083, +0.0082) | +0.0210<br>(+0.0144, +0.0273) | +0.0131<br>(+0.0069, +0.0194) |
| Acetylation K | −0.1003<br>(−0.1421, −0.0555) | −0.2616<br>(−0.2788, −0.2424) | −0.0021<br>(−0.0182, +0.0124) | +0.0458<br>(+0.0380, +0.0540) |

| PTM task | TT | TU | UT | UU |
| --- | --- | --- | --- | --- |
| Methylation K/R | −0.0530<br>(−0.1367, +0.0338) | −0.2585<br>(−0.2802, −0.2347) | −0.0150<br>(−0.0469, +0.0091) | +0.0087<br>(+0.0035, +0.0140) |
| Methylation R | −0.0545<br>(−0.1313, +0.0221) | −0.2817<br>(−0.3056, −0.2550) | +0.0025<br>(−0.0237, +0.0221) | +0.0161<br>(+0.0100, +0.0225) |
| Sumoylation K | −0.0148<br>(−0.0304, +0.0018) | −0.1196<br>(−0.1347, −0.1049) | −0.0131<br>(−0.0282, +0.0009) | +0.0309<br>(+0.0221, +0.0397) |
| Ubiquitination K | −0.0049<br>(−0.0130, +0.0027) | −0.0294<br>(−0.0362, −0.0229) | −0.0101<br>(−0.0173, −0.0028) | +0.0287<br>(+0.0227, +0.0346) |
| N-Glycosylation N | −0.0185<br>(−0.0426, −0.0015) | −0.0339<br>(−0.0408, −0.0279) | −0.0040<br>(−0.0083, −0.0003) | +0.0022<br>(+0.0002, +0.0041) |
| **ESM-2** | | | | |
| Phosphorylation S/T | +0.0311<br>(+0.0273, +0.0351) | −0.0266<br>(−0.0319, −0.0215) | +0.0236<br>(+0.0197, +0.0272) | +0.0308<br>(+0.0276, +0.0343) |
| Phosphorylation Y | +0.0564<br>(+0.0473, +0.0661) | +0.0149<br>(+0.0059, +0.0244) | +0.0465<br>(+0.0390, +0.0538) | +0.0324<br>(+0.0253, +0.0395) |
| Acetylation K | +0.0247<br>(+0.0103, +0.0399) | −0.1776<br>(−0.1955, −0.1606) | +0.0119<br>(−0.0051, +0.0287) | +0.0628<br>(+0.0554, +0.0711) |
| Methylation K/R | +0.0725<br>(+0.0149, +0.1313) | −0.2488<br>(−0.2717, −0.2226) | +0.0305<br>(+0.0041, +0.0501) | +0.0293<br>(+0.0233, +0.0356) |
| Methylation R | +0.0704<br>(+0.0279, +0.1071) | −0.2238<br>(−0.2492, −0.1961) | +0.0278<br>(+0.0016, +0.0454) | +0.0341<br>(+0.0263, +0.0422) |
| Sumoylation K | +0.0356<br>(+0.0232, +0.0483) | −0.0663<br>(−0.0797, −0.0526) | +0.0163<br>(+0.0029, +0.0300) | +0.0600<br>(+0.0499, +0.0694) |
| Ubiquitination K | +0.0453<br>(+0.0389, +0.0517) | −0.0114<br>(−0.0188, −0.0039) | +0.0162<br>(+0.0067, +0.0252) | +0.0452<br>(+0.0385, +0.0517) |
| N-Glycosylation N | +0.0141<br>(+0.0089, +0.0198) | −0.0666<br>(−0.0766, −0.0555) | +0.0050<br>(+0.0007, +0.0094) | +0.0059<br>(+0.0040, +0.0080) |
| **ProtT5** | | | | |
| Phosphorylation S/T | +0.0307<br>(+0.0269, +0.0344) | −0.0346<br>(−0.0398, −0.0292) | +0.0217<br>(+0.0178, +0.0254) | +0.0317<br>(+0.0284, +0.0350) |
| Phosphorylation Y | +0.0621<br>(+0.0526, +0.0715) | +0.0133<br>(+0.0037, +0.0238) | +0.0493<br>(+0.0419, +0.0565) | +0.0360<br>(+0.0288, +0.0428) |
| Acetylation K | +0.0088<br>(−0.0106, +0.0285) | −0.2318<br>(−0.2505, −0.2129) | +0.0225<br>(+0.0064, +0.0372) | +0.0660<br>(+0.0583, +0.0741) |
| Methylation K/R | +0.0716<br>(+0.0282, +0.1192) | −0.2414<br>(−0.2641, −0.2167) | +0.0391<br>(+0.0102, +0.0597) | +0.0301<br>(+0.0240, +0.0365) |
| Methylation R | +0.0429<br>(−0.0028, +0.0878) | −0.2431<br>(−0.2709, −0.2132) | +0.0446<br>(+0.0181, +0.0628) | +0.0358<br>(+0.0275, +0.0443) |
| Sumoylation K | +0.0351<br>(+0.0216, +0.0478) | −0.0735<br>(−0.0874, −0.0598) | +0.0075<br>(−0.0093, +0.0238) | +0.0677<br>(+0.0579, +0.0764) |
| Ubiquitination K | +0.0484<br>(+0.0414, +0.0548) | −0.0127<br>(−0.0205, −0.0051) | +0.0198<br>(+0.0097, +0.0287) | +0.0505<br>(+0.0434, +0.0573) |
| N-Glycosylation N | +0.0114<br>(+0.0040, +0.0207) | −0.0631<br>(−0.0746, −0.0510) | +0.0034<br>(−0.0009, +0.0078) | +0.0066<br>(+0.0045, +0.0089) |

**Supplementary Table 17 | Independent mouse dataset: ESM-2 contribution in six cells and composition of the training partitions (Supplementary Note 9).** a, Δ is ESM-2 minus the sequence-only model trained on the same construction, for ensembles of two initialisations, averaged over three protein-disjoint splits. The interval below it is the 95% joint protein bootstrap interval of the same mean (2,000 resamples of whole proteins drawn from the union of the three test partitions; Methods), and the next column gives the three per-split values. Real > permuted counts splits in which the real feature’s AUROC exceeded that of its permuted copy on the same test. Sequence-only AUROC is the mean over splits of the baseline trained on that construction and scored on that test. Cells are named by training construction, then test construction (T, threshold-sampled; M, ratio-matched; U, unrestricted). The two test constructions are the same for all three training sets: on average 12,103 sites per split with positive rate 0.211 for T and 15,096 with 0.169 for U. b, Training partitions, means over the three splits; pure-positive sites are training sites on proteins without a negative in the partition.

**a, ESM-2 contribution**

| Cell | Training | Test | ΔAUROC (95% interval) | ΔAUROC by split | ΔAUPRC | Permuted ΔAUROC | Real > permuted | Sequence-only AUROC |
| --- | --- | --- | --- | --- | --- | --- | --- | --- |
| TT | Threshold-sampled | Threshold-sampled | +0.0096<br>(−0.0172, +0.0332) | +0.0300<br>−0.0177<br>+0.0164 | −0.0018 | −0.1276 | 3/3 | 0.909 |
| TU | Threshold-sampled | Unrestricted | −0.2117<br>(−0.2245, −0.1982) | −0.2064<br>−0.2395<br>−0.1893 | −0.4115 | −0.1179 | 0/3 | 0.912 |
| MT | Ratio-matched | Threshold-sampled | +0.0249<br>(+0.0182, +0.0317) | +0.0202<br>+0.0202<br>+0.0343 | +0.0401 | −0.0058 | 3/3 | 0.904 |
| MU | Ratio-matched | Unrestricted | +0.0204<br>(+0.0163, +0.0254) | +0.0201<br>+0.0187<br>+0.0225 | +0.0398 | −0.0046 | 3/3 | 0.915 |
| UT | Unrestricted | Threshold-sampled | +0.0278<br>(+0.0218, +0.0335) | +0.0218<br>+0.0321<br>+0.0295 | +0.0496 | −0.0004 | 3/3 | 0.904 |
| UU | Unrestricted | Unrestricted | +0.0206<br>(+0.0165, +0.0248) | +0.0190<br>+0.0228<br>+0.0199 | +0.0413 | −0.0042 | 3/3 | 0.916 |

**b, Training partitions, mean over three splits**

| Training construction | Training sites | Positives | Negatives | Positive rate | Pure-positive sites | Proteins |
| --- | --- | --- | --- | --- | --- | --- |
| Threshold-sampled | 92,866 | 20,133 | 72,733 | 0.217 | 14.7% | 5,651 |
| Ratio-matched | 92,866 | 20,133 | 72,733 | 0.217 | 0.26% | 5,651 |
| Unrestricted | 120,646 | 20,133 | 100,513 | 0.167 | 0.11% | 5,651 |
